# CRISPR-Mediated Allele-Selective Excision of Mutant *HTT* in Huntington’s Disease

**DOI:** 10.64898/2026.12.09.772545

**Authors:** Lily M. A. Rahnama, Rania F. Haddad, Deirdre A. Killebrew, Christy George, Shaan K. Gogna, Margaret Brown, Viviana Salinas-Rios, James R. Hahn, Meika Travis, Kayla Saikaly, Sophie Hu, Gregory A. Mohl, Can Wang, Claire D. Clelland, Russell R. Lonser, Victor S. Van Laar, Ross C. Wilson

## Abstract

Huntington’s disease (HD) is caused by a polyglutamine (CAG) repeat expansion in the *HTT* gene, and affected individuals are nearly always heterozygous. Wild-type huntingtin is required for axonal transport, autophagy, transcriptional regulation, and BDNF production, so a therapy that lowers both alleles risks removing an essential protein. Mutant allele-selective editing strategies avoid that risk, and editing at the DNA level can accomplish it permanently.

Here we describe a guide RNA pair that excises mutant *HTT* exon 1 selectively. We designed three novel intronic guides within the 128 bp window of *HTT* intron 1 retained in the R6/2 transgene, each also compatible with the human gene, and paired them with established PAM-creating SNP-dependent guides. PCR across the predicted deletion in wild-type human iPSCs identified SNP1 + iA as the most efficient pair, and next-generation sequencing of cells treated with each guide individually revealed modifications of 62.6% of reads for the intronic guide iA and 57.7% for SNP1. In HD patient iPSCs heterozygous for SNP1, with the PAM-creating variant carried by the mutant (expanded) allele, an inversion-detection PCR indicated single-allele editing: SNP1 + iA produced one inversion product whereas the non-selective SNP2 + iA produced two. Droplet digital PCR (ddPCR) of treated cells measured 18.26% excision and 4.86% inversion, attaining a combined 22.52% out of a theoretical maximum of 50%, indicating the modification of ∼45% of mutant alleles. Mutant huntingtin protein was reduced in patient cells according to western blot and homogeneous time-resolved fluorescence (HTRF), and the extent of reduction was comparable with a non-allele specific control. The same treatment in differentiated R6/2-derived neural stem cells produced similar results; across all editing outcomes, cumulative editing was 49.6%, and mutant protein reduction was confirmed via HTRF and immunocytochemistry.

Genome-wide off-target nomination by UNCOVER-seq identified 376 candidate sites, assayed by rhAmpSeq in both wild-type and HD patient iPSCs. Editing above background was confirmed at 13 sites in wild-type and 8 sites in HD cells, with mean cumulative frequencies of 0.34% and 0.32% respectively. All but one site was below 0.5%: the exception was an intergenic locus on chromosome 6 at 2.64% and 1.5%. One confirmed site was exonic (CPXM2, 0.42% and 0.18%), and no translocations were identified in either on-target or off-target sites. Lastly, intrastriatal convection enhanced delivery of SNP1 + iA to R6/2 mice produced the expected excision products in striatal genomic DNA by two delivery methods, peptide-conjugated ribonucleoprotein and a dual-vector AAV system in the RecV1 capsid, and these were absent from animals receiving non-targeting controls. ddPCR quantification of total editing across multiple editing outcomes was 4.76 ± 0.66% of total alleles against 0.16% in an animal receiving non-targeting vector. Two-cut excision at this mutant locus therefore occurs in the adult HD mouse striatum both without a viral vector and from a vector-delivered editor. Establishing SNP1 + iA as an allele-selective excision strategy with a low measured off-target burden in both human HD patient cells and HD model mice.

**Summary:** A guide RNA pair combining a SNP-dependent cut with a novel intronic cut excises mutant *HTT* exon 1 selectively from the expanded allele in Huntington’s disease patient cells, reducing mutant huntingtin protein without detectable editing of the wild-type allele. The same pair completes a two-cut excision in the striatum of R6/2 mice after intrastriatal convection enhanced delivery as either ribonucleoprotein or dual-vector AAV.

## INTRODUCTION

Huntington’s disease (HD) is an autosomal dominant progressive neurodegenerative disorder caused by a CAG repeat expansion (over ∼30) within the huntingtin (*HTT)* gene. Repeat lengths below 26 are normal and lengths of over 40 are fully penetrant, with repeat length inversely correlated with age of disease onset^1,2^. The mutation creates a polyglutamine-expanded huntingtin protein that misfolds, aggregates, and causes progressive degeneration starting in striatal-based medium spiny neurons. The striatum is part of the basal ganglia, and diseases affecting this region produce symptoms including involuntary movements, impaired coordination, psychiatric and personality changes, and weight loss, leading to the death of the patient within 10–20 years^3^. There is currently no disease-modifying therapy.

Because the expansion is dominant and most patients are heterozygous for the mutation^4^, most patients retain one wild-type (WT) allele. WT HTT is indispensable, facilitating protein-protein interactions with over a dozen proteins involved in diverse cellular processes including endocytosis, transcription, reactive oxygen species detection, DNA damage repair, vesicle and axonal transport, and postsynaptic signaling^5–12^. Indeed, homozygous *HTT* knockout mice exhibit embryonic lethality^13,14^ and conditional knockout in adult mice produces progressive neurodegeneration^15^, proving WT HTT’s necessity. The therapeutic target therefore is the mutant *HTT* allele (m*HTT*) specifically, not huntingtin as a whole.

The modalities that have reached patients in clinical trials do not make that distinction efficiently. Non-selective lowering via antisense oligonucleotides (ASOs) or miRNA reduce both alleles. Allele-selective ASOs preserve WT HTT but act on RNA, so mutant transcript continues to be produced, and treatment involves repeated intrathecal dosing indefinitely. Small molecule splicing modulators developed so far are also non-selective and have the issue of dose-limiting toxicity. None of these limitations is caused by patient selection or dose, but instead where in the central dogma the therapy acts.

Editing the DNA addresses both issues at once, but only if the edit can be made selective; that is the key problem this work addresses. The constraints come mostly from structure: allele-selectivity requires a sequence difference between the two alleles, which the CAG expansion itself cannot provide, since guides targeting the repeat cannot distinguish an expanded allele from a WT allele. Protospacer adjacent motif (PAM) altering single nucleotide polymorphisms (SNPs) in linkage disequilibrium with the expansion supply the difference, but a strategy dependent on two SNPs *in cis* restricts eligibility to a small fraction of patients^16,17^. Pairing one SNP-dependent cut with one non-selective intronic cut broadens the treatable population^18^, but the intronic targets used in that work are absent in the one mouse model with a disease course fast enough to assess phenotypic rescue. Each limitation narrows the space for the next experiment.

A notable gap remains between that work and phenotypic evaluation. Full-length transgenic models, including BACHD and YAC128, recapitulate the genetic context of human HD with the complete HTT coding sequence, but suffer from multiple transgene integrations and develop phenotypes slowly over 6-12 months, requiring prolonged studies to assess therapeutic efficacy^19–23^. These phenotypes can potentially be confounding; both models gain weight due to the impact of full length mHTT on the IGF pathway, though there are conflicting opinions whether the weight gain is sufficient to confound behavioral assessments^24,25^. YAC mice display mHTT-positive inclusions in their striatal nuclei much like HD patients, while BACHD mice do not^19,26^. Finally, both models are resistant to somatic and germline CAG expansions, a benefit not experienced by the human HD population^27^. Knock-in (KI) models like zQ175 preserve the endogenous mouse *Htt* locus and lack multiple integrations, but also display subtle and delayed phenotypes, with some lines developing minimal motor deficits by 12 months of age^28^. Despite the genetic simplicity, these mice also suffer from weight gain and delayed phenotypes^28^.

In contrast, the R6/2 mouse model has a single transgene insertion, developing a disease phenotype by 4-6 weeks and succumbing to the disorder by 12-16 weeks^29,30^. This shortened timeline makes R6/2 the preferred model for preclinical studies. The disease course more accurately recapitulates the human HD phenotype, including chorea, progressive lack of motor coordination, weight loss, and shortened lifespan. During integration, however, the R6/2 transgene rearranged^31^, leaving a 128 bp window of intron 1 accessible for guide placement. This rearrangement eliminated the sites used in prior mutant allele-selective studies^18^, necessitating the creation of novel intronic guides.

Here we design three novel intronic guides within that 128 bp window, each also targeting the human *HTT* gene, allowing each SNP-intron pair to be evaluated in HD patient cells and in the R6/2 mouse model (Figure 1). Out of nine candidate combinations, we identify SNP1 + iA as the lead pair based on its high efficiency and its compatibility with a substantial patient population. We establish allele selectivity in heterozygous patient iPSCs, quantify editing outcomes, demonstrate mutant huntingtin protein reduction across orthogonal assays in human and mouse cells, profile human off-target activity genome-wide, and show that the lead pair completes two-cut excision in the adult R6/2 striatum after delivery as either ribonucleoprotein or dual-vector AAV.

**Figure 1:**
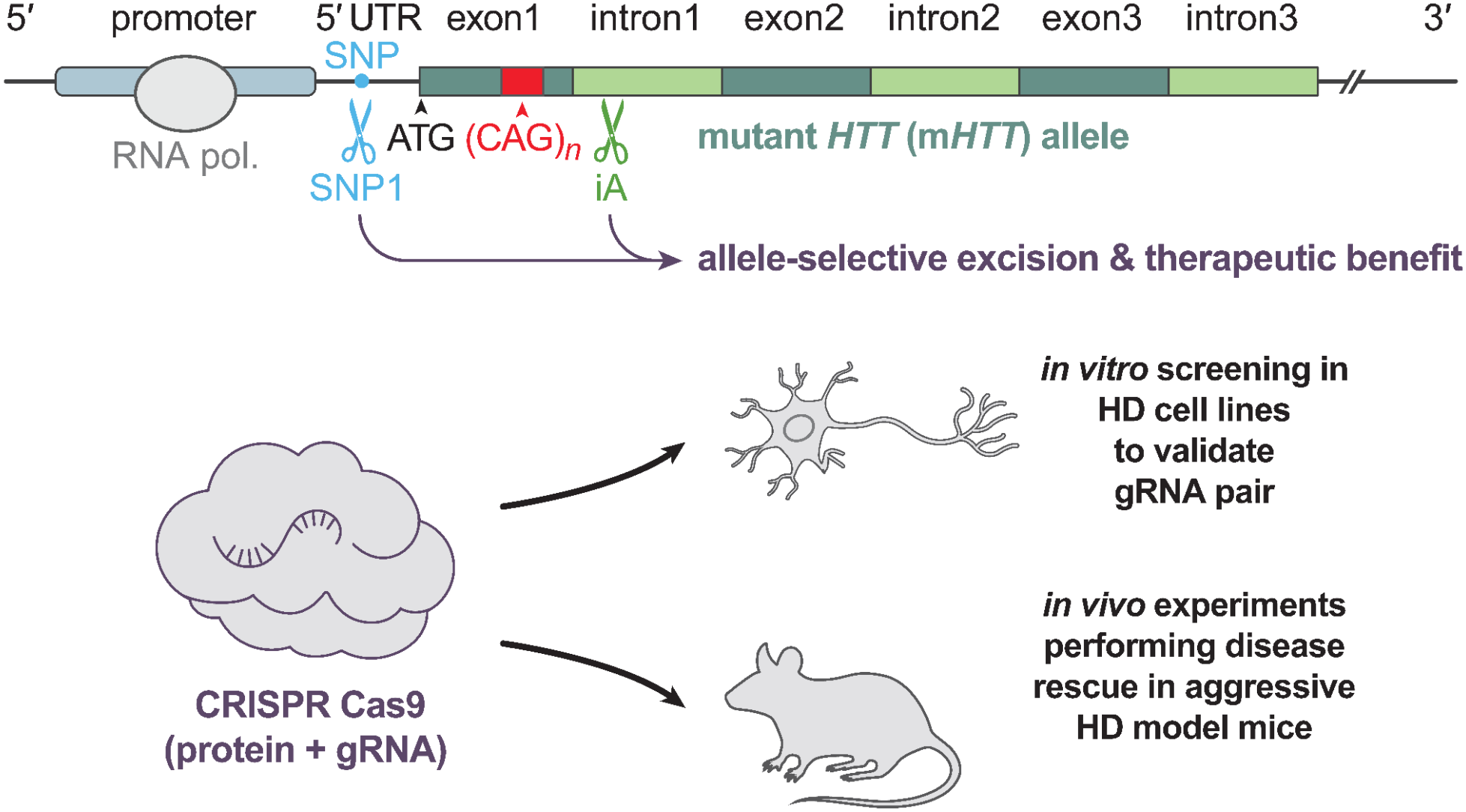
Overview of the allele-selective strategy for CRISPR-mediated targeting of a pathogenic m*HTT* allele. Top: diagram depicting human HTT gene, with scissors depicting upstream SNP-dependent (blue) and nonselective (green) Cas9-targeted regions. Bottom: Cas9 enzyme and its *in vitro* and *in vivo* delivery.

## RESULTS

### Development of a genome editing strategy addressing model and cross-species complexities

The concept of using SNPs that alter the presence of a PAM site was trialed by Shin *et al*. in 2016^16^ and 2022^17^. Testing an array of editing strategies, they identified a candidate strategy that targeted two SNPs, creating a 44 kb excision containing the human promoter, transcription start site, and exons 1–3. This study demonstrated the feasibility of large genomic excisions in inactivating the mutant allele while also preserving WT *HTT.* However, this work faced a critical limit: the requirement for two specific SNPs in *cis* on the mutant allele severely restricted patient applicability.

Monteys and colleagues addressed this limitation by developing a hybrid strategy pairing one SNP-dependent cut (rs2857935, named SNP1) with one non allele-selective intronic cut, therefore eliminating the requirement for a second mutant allele-specific SNP and broadening the treatable population^18^. They validated this approach *in vivo* using recombinant rAAV-SpCas9 or gRNA delivery in BACHD mice, demonstrating mHTT reduction of 60% in treated hemispheres three weeks post-injection. However, the study did not assess impacts on mouse behavior or lifespan, likely because BACHD mice require extended observation prior to developing motor phenotypes or reduced lifespan.

To develop a mutant human allele-selective editing strategy compatible with the rapidly progressing R6/2 mouse model, we designed several novel gRNAs targeting the limited 128 bp region within the transgenic intron 1 fragment suitable for placement (Figure 2A). Three candidate gRNAs (iA, iB, and iC, Table S3) were created to be paired with established SNP-dependent gRNAs in the 5′ UTR (SNP1 and SNP2) and the promoter (SNP3) that enable cutting solely on the mutant human allele^18^ (Figure 2B, C).

**Figure 2:**
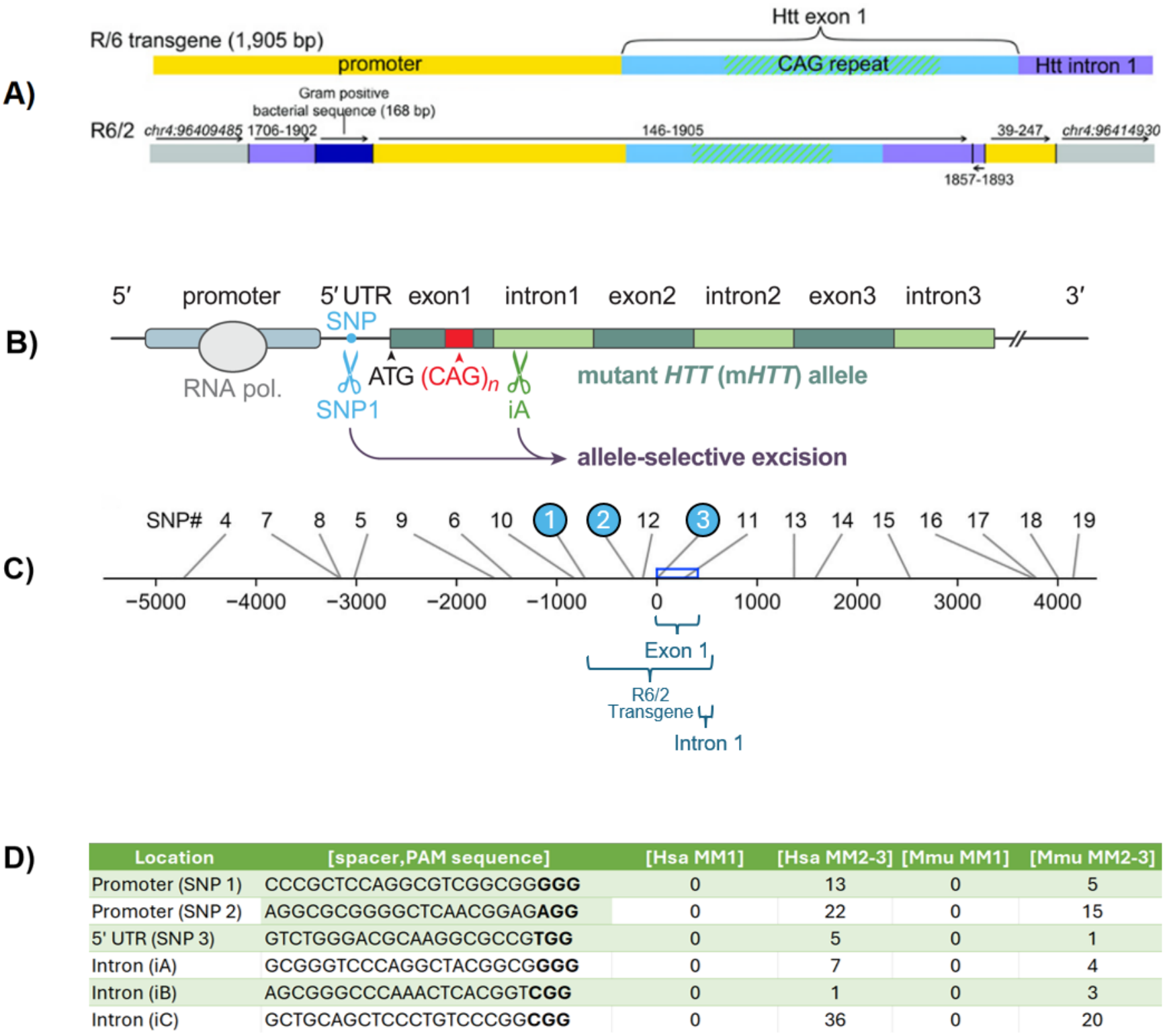
Candidate gRNA sequences, predicted off-target landscape, and schematics for CRISPR-mediated editing of human *HTT*. A) Diagram of R6/2 transgene rearrangement (bottom) compared to the original sequence (top), adapted from Chiang *et al*.^31^ B) Diagram depicting human *HTT* gene, with scissors depicting upstream SNP-dependent (blue) and nonselective (green) Cas9 RNP targeted regions. Several SNPs in the 5′ UTR or promoter may create a PAM site solely on the mutant allele. C) Diagram of human *HTT* gene with top three candidate SNPs (labeled 1, 2, and 3) positioned relative to exon 1. An overlay depicts the region included in the R6/2 model mouse transgene, illustrating the limited genomic context available, adapted from Fang *et al*.^32^ and Monteys *et al*.^18^ D) Candidate gRNA sequences for established SNP-dependent gRNAs targeting the promoter (SNP1, SNP2) or 5′ UTR (SNP3) and novel intronic gRNAs (iA, iB, iC) are shown with their protospacer adjacent motif (PAM) sequences (bold). Off-target site predictions were generated using Cas OFFinder, considering sites with up to 3 mismatches (MM) between the spacer sequence and the genomic sites in human (Hsa) and mouse (Mmu) genomes.

Off-target predictions for all novel and established gRNAs were generated using Cas-OFFinder in both human and mouse genomes, considering sites with up to 3 mismatches (MM) between the spacer sequence and potential targets (Figure 2D). All three SNP-dependent gRNAs and all three intronic gRNAs showed zero predicted off-target sites with only a single mismatch (MM1) in both humans and mice. Within the SNP-dependent gRNAs, SNP3 was predicted to have the fewest off-targets (5 sites with MM2–3 in human, 1 in mouse), while SNP1 and SNP2 had more. For the novel intronic group, iB had the most promising off-target profile (1 site with MM2–3 in human, 3 in mouse), followed closely by iA. Predicted off-target burden was not the sole criterion for selection. Because computational prediction can correlate poorly with measured editing, we prioritized *in vitro* excision efficiency at this point and addressed off-target activity experimentally.

### Paired SNP-Dependent and intronic gRNAs excise *HTT* in WT human iPSCs

To evaluate the genome editing efficiency of our candidate gRNA combinations without the confounding influence of SNP heterozygosity present in HD patient cell lines, we electroporated RNPs into WT human iPSCs homozygous for all 3 established SNPs. We visualized *HTT* excision via PCR amplification across the predicted deletion site, assessing all nine possible combinations of SNP-dependent gRNAs (SNP1, SNP2, SNP3) paired with novel intronic gRNAs (iA, iB, iC) as well as a previously established intronic gRNA (i3)^33^. PCR analysis revealed robust excision products matching their predicted sizes, indicating successful deletion of the DNA sequence (Figure 3A). Qualitative assessment of amplicon intensity revealed different editing efficiencies across candidates. SNP1 + iA produced the greatest reduction in full length *HTT* across all novel and previously established pairs, followed by SNP2 pairings.

**Figure 3:**
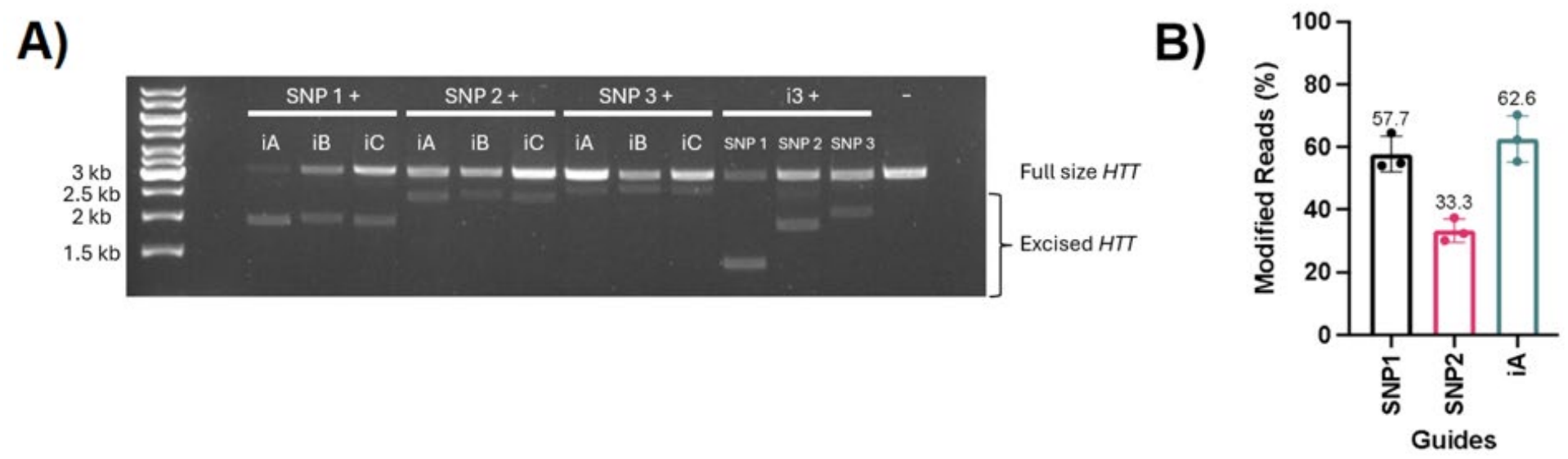
Novel RNP pairs efficiently excise HTT DNA in WT human iPSCs. A) PCR analysis of genomic DNA from WT human iPSCs homozygous for SNP1-3, electroporated with paired RNP approaches. Top band (∼3.1 kb) represents unedited full size HTT; lower bands represent excised HTT following dual cutting. Each SNP-dependent gRNA (SNP1-3) was paired with novel intronic gRNAs (iA, iB, iC) or control intronic gRNA i3 from prior studies^33^. SNP1 + iA generated the strongest reduction in full-size HTT. (-), unedited control. B) Next Generation Sequencing (NGS) quantification of genomic modifications in WT iPSCs treated with individual guides (SNP1, SNP2, or iA alone). Modified reads (%) indicate percentage of reads with insertions or deletions at the target site. Dots represent biological replicates; bars represent mean ± SD.

To quantify editing outcomes of these three candidate RNPs more precisely, we performed next-generation sequencing (NGS) analysis on genomic DNA from WT human iPSCs treated with individual guides (SNP1, SNP2, or iA, Figure 3B). NGS revealed that iA achieved the highest percentage of modified reads (62.6%), and SNP1 significantly outperformed SNP2 (57.7% and 33.3% respectively). While SNP1 + iA showed the most promise in editing WT iPSCs, we next assessed this combination alongside other candidates in therapeutically relevant HD patient and HD mouse model cells.

### SNP1 + iA Achieves Mutant Allele-Selective Excision in Human HD Patient iPSCs and R6/2 mouse neural stem cells

Having tested allele-selective candidate strategies in WT human iPSCs, we next evaluated their performance in therapeutically relevant HD patient-derived iPSCs (ND41656, NINDS) and R6/2 mouse derived NSCs (160Q, Jax). Importantly, ND41656 iPSCs are heterozygous for SNP1 and homozygous for SNP2 and SNP3. Critically, the PAM-creating SNP1 variant is carried on the expanded allele (57 CAG repeats, compared with 17 on the WT allele), confirmed by Sanger sequencing. SNP1-dependent cutting can therefore occur only on the mutant allele, whereas SNP2 and SNP3-dependent cutting occurs on both. This genotype allows us to distinguish truly mutant allele-selective editing (SNP1 combinations) from non-selective editing (SNP2/3 combinations).

Both SNP1 + iA or SNP2 + iA pairs produced robust excision bands at their predicted sizes across multiple replicates, illustrating effective dual-cutting and deletion of *HTT* exon 1 (Figure 4A). However, due to the 120 bp difference (in this cell line) between mutant and WT alleles, and the large size of the amplicons for the assay (3 kb unedited), gel electrophoresis could not resolve whether editing occurred solely on the mutant allele. We therefore designed a “gain of function” PCR using two forward primers that amplify only if the excised sequence had been inverted, producing smaller products with better size resolution. We found that the SNP2 + iA edit was inverting both WT and m*HTT* DNA, whereas the SNP1 + iA edit only detectably inverts m*HTT* (Figure 4B). This is evident in the quantity of inversion bands produced: SNP2 + iA generates two bands at 1.25 kb and 1.4 kb, while SNP1 + iA only generates one at 850 bp. These results suggest that the SNP1 + iA approach is predominantly mutant allele selective in HD patient cells.

**Figure 4:**
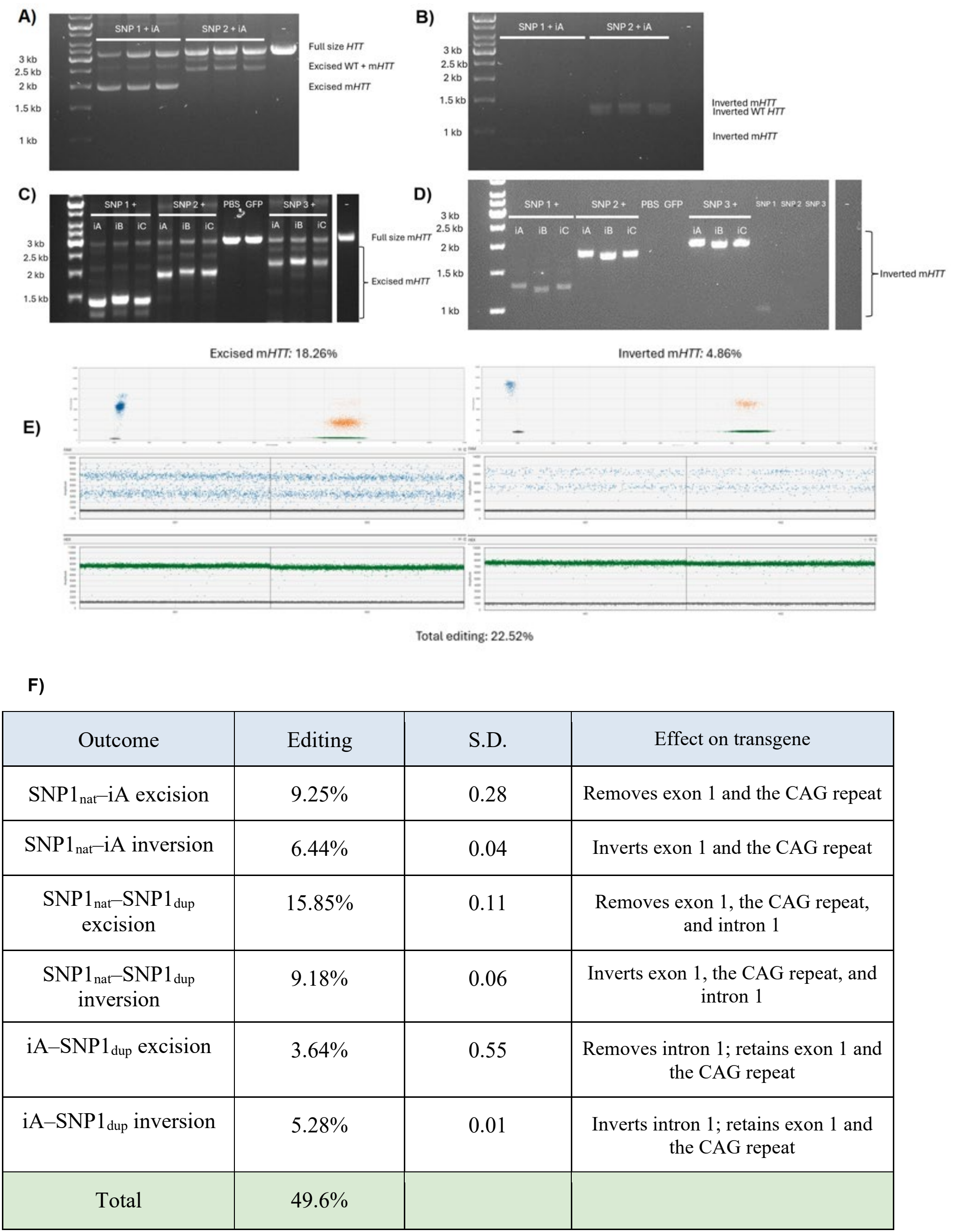
SNP1 + iA produces mutant allele-selective excisions and inversions in human HD patient cells and R6/2 mouse cells. A) PCR analysis of excision outcomes in HD patient derived iPSCs (ND41656, heterozygous for SNP1, homozygous for SNP2) electroporated with SNP1 + iA or SNP2 + iA. Top band (∼3.1 kb) represents unedited full size *HTT*; lower bands represent excised *HTT* following dual cutting. (-), unedited control. B) Inversion PCR using two forward primers to detect inverted *HTT* outcomes. C) PCR analysis of excision outcomes in R6/2 derived neural stem cells (160Q) electroporated with all nine RNP combinations (SNP1-3 paired with iA-C). Top band (∼3.1 kb) represents unedited full size *HTT*; lower bands represent excised *HTT* following dual cutting. PBS, GFP,-; unedited controls. D) Inversion PCR using two forward primers in R6/2 NSCs. E) Digital droplet PCR (ddPCR) quantification of excision and inversion frequencies in HD patient iPSCs treated with SNP1 + iA. Table F) ddPCR quantification of multiple excision and inversion outcomes possible due to R6/2 transgene rearrangement.

Digital droplet PCR (ddPCR) quantified multiple outcomes. SNP1 + iA produced 18.26% excision efficiency and 4.86% inversion efficiency, a combined frequency of 22.52% (Figure 4E). Because only one of the two alleles carries the SNP1 PAM, the theoretical maximum is 50%, so this corresponds to the modification of ∼45% of mutant alleles. These quantitative results confirm the significant excisions and inversions observed via gel electrophoresis and establish baseline efficiency in the therapeutically relevant HD patient cells.

We next evaluated editing in R6/2-derived neural stem cells, testing all nine guide combinations alongside negative controls. Importantly, the previously-reported intronic gRNA i3 is incapable of targeting the R6/2 transgene, so it could not be used as a positive editing control. PCR showed excision products for each combination, with SNP1 + iA–C outperforming SNP2 and SNP3 combinations (Figure 4C). Control conditions (PBS, GFP, − unedited) produced no excision products.

Inversion analysis revealed that SNP1 alone (without an intronic gRNA) was sufficient to produce an inversion product (Figure 4D). The R6/2 transgene contains a duplicate SNP1 cut site downstream of the repeat expansion (SNP1_dup_), enabling the natural upstream SNP1 (SNP1_nat_) and SNP1_dup_ to create dual double strand breaks and inversions without requiring a second gRNA. This layout complicates direct comparison of inversion rates across SNP-dependent gRNAs, but qualitatively these results demonstrate that our novel gRNA combinations efficiently produce both excision and inversions at the DNA level in human HD patient cells and R6/2 mouse neural stem cells.

To quantify editing via ddPCR in R6/2 NSCs, we designed primer pairs surrounding several possible excision or inversion sites (Table S4, S5). Across all measured editing outcomes, cumulative editing was 49.6% (Figure 4F). The SNP1_nat_–SNP1_dup_ excision was substantially more efficient than the SNP1_nat_–iA excision. Two non-exclusive explanations could account for this. SNP1 may simply be the more efficient cutter, favoring any outcome requiring only SNP1 cuts. Alternatively, if the iA cut site is perfectly repaired more often, perfect repair would progressively decrease the pool of alleles available to complete an iA-dependent excision. Both place the rate limiting step at iA cutting instead of fragment size, consistent with our observation that the larger SNP1_nat_–SNP1_dup_ excision is not less efficient than the smaller SNP1_nat_–iA excision, despite the kinetic expectation that a larger fragment would be less likely to diffuse away before incorporation via NHEJ.

### Editing Reduces Mutant Huntingtin Protein in Patient-derived Cells and R6/2 Neural Stem Cells

Having evaluated genome editing efficiency in HD patient-derived iPSCs, we next tested whether DNA-level modifications translated into reduction of mHTT protein, a critical therapeutic endpoint. We evaluated mHTT protein levels in patient cells using two orthogonal methods: Western blot and homogeneous time-resolved fluorescence (HTRF) quantification.

Western blot using an antibody specific for mutant HTT revealed reduced signal in SNP1 + iA treated samples compared to off-target control, confirmed by densitometric quantification (p<0.0001 vs. off-target control) (Figure 5A, B). The non allele-selective positive control RNP also produced an intermediate reduction (p <0.001 vs off-target control). SNP1 + iA therefore achieved mHTT reduction comparable to a non allele-selective approach while retaining mutant allele selectivity.

**Figure 5.**
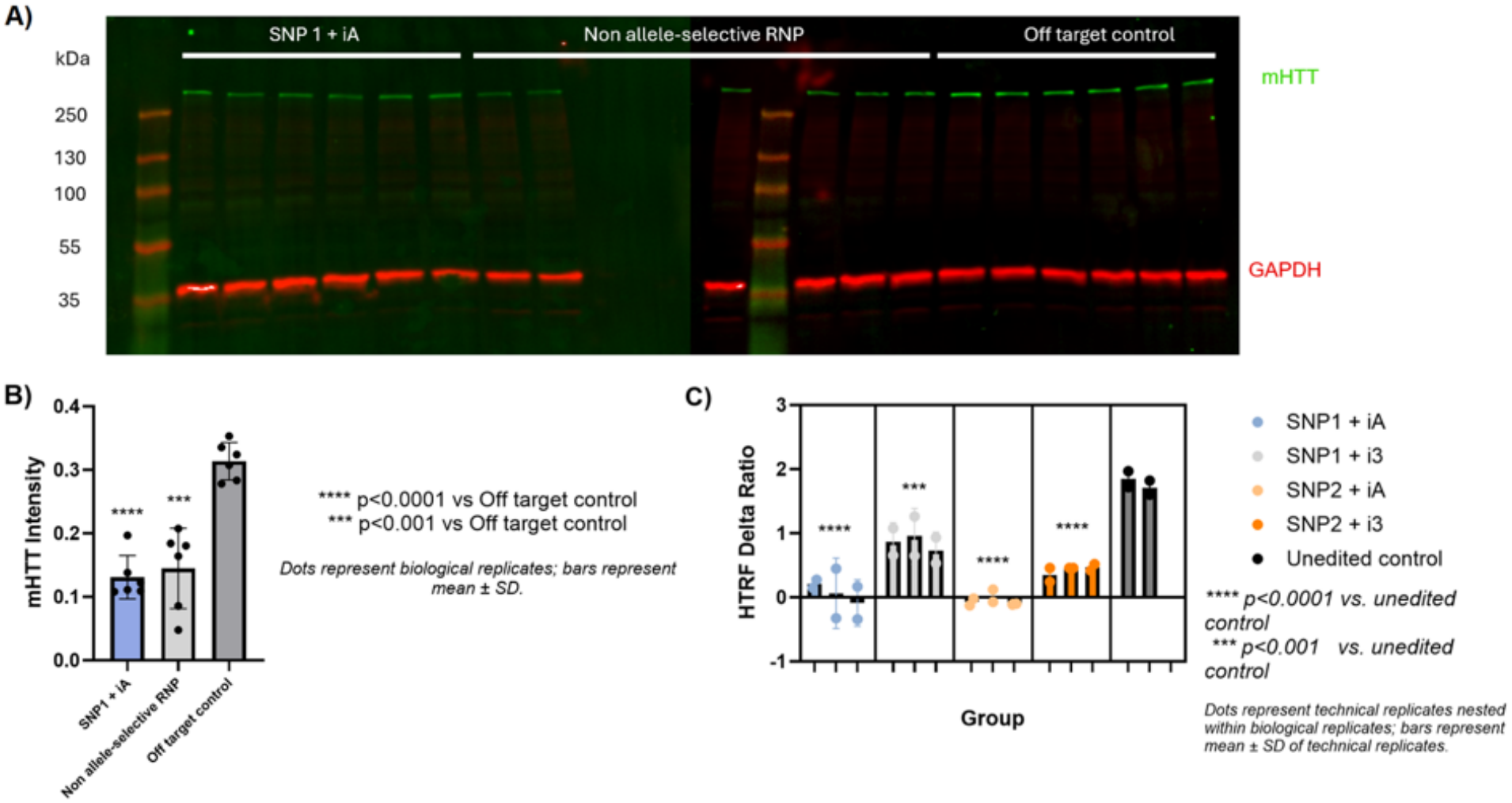
(*previous page*): RNP-mediated excisions reduce mHTT protein in HD patient derived iPSCs. A) Western blot depicting mHTT protein in HD iPSCs electroporated with SNP1 + iA, non allele-selective RNP (GGG from Ekman *et al*.^34^, targeting HTT exon 1), or off-target control RNP. mHTT (green, top band > 250 kDa) and GAPDH loading control (red, ∼37 kDa) are shown. B) Densitometric quantification of Figure 5A using FIJI. mHTT intensity was normalized to GAPDH signal. Dots represent biological replicates; bars represent mean ± SD. Statistical significance determined by unpaired t-test (Prism). C) Homogeneous time-resolved fluorescence (HTRF) quantification of soluble mHTT in HD iPSCs treated with SNP1 + iA, SNP1 + i3 (control intronic gRNA), SNP2 + iA, SNP2 + i3, or left unedited. HTRF Delta Ratio reflects mHTT protein levels. Dots represent technical replicates nested within biological replicates; bars represent mean ± SD of technical replicates. Statistical significance determined by one way ANOVA.

HTRF of soluble mHTT was consistent with this outcome (Figure 5C). SNP1 + iA and SNP2 + iA both reduced signal relative to unedited control (p<0.0001), as did established positive editing controls SNP1 + i3 and SNP2 + i3. Notably, both SNP1 + iA and SNP2 + iA produced comparable protein reduction despite SNP2’s lack of mutant allele selectivity in this patient cell line, which highlights selectivity over potency as the distinguishing property of the SNP1 pair.

In differentiated R6/2 derived NSCs, which don’t express mHTT protein expression prior to differentiation^35^, SNP1 + iA produced a highly significant (∼70%) reduction in mHTT protein levels (p<0.0001 vs unedited control) by HTRF (Figure 6A). Off-target control RNP showed a slight but statistically significant reduction (p<0.01 vs unedited control), although substantially less than SNP1 + iA, suggesting a degree of non-specific editing or cell stress from RNP delivery. Immunocytochemistry provided an adjacent measure; differentiated R6/2 NSCs were stained for mutant huntingtin and NeuN (Figure 6B), and an automated image analysis pipeline counted mHTT-positive puncta and NeuN-positive cells normalized to total NeuN-positive cell number (Figure 6C). SNP1 + iA demonstrated the greatest reduction among the conditions tested.

**Figure 6:**
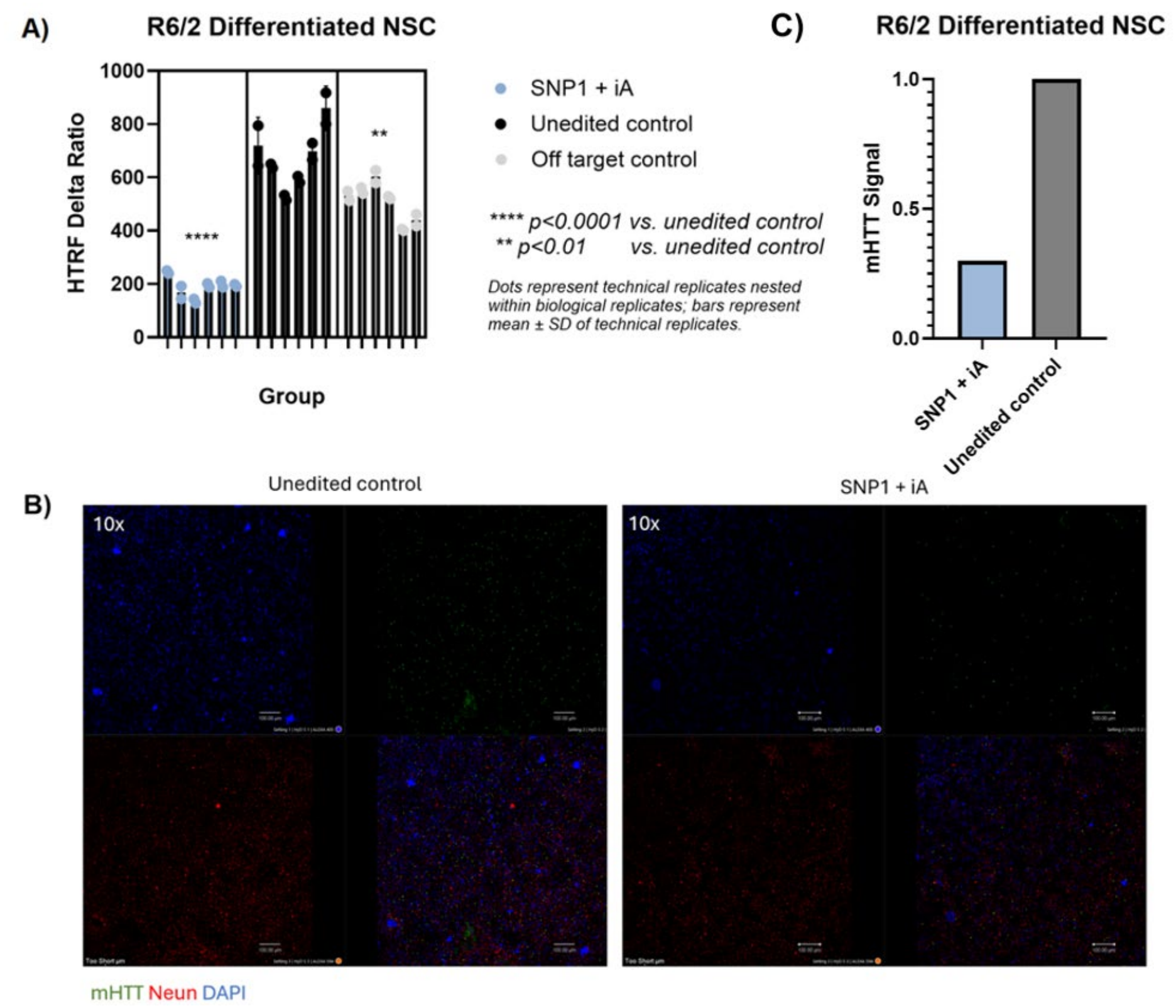
RNP-mediated editing reduces mHTT protein in R6/2 mouse derived neural stem cells. A) HTRF quantification of soluble mHTT in differentiated R6/2 NSCs electroporated with SNP1 + iA, off-target control RNP, or left unedited. Dots represent technical replicates nested within biological replicates; bars represent mean ± SD of technical replicates. B) Representative immunocytochemistry images of differentiated R6/2 NSCs stained for mHTT (green, EM48 antibody), NeuN (red, neuronal marker) and DAPI (blue, nuclei). Scale bar: 100 µm. C) Quantification of mHTT aggregate puncta from B, counted by automated image analysis (FIJI) with thresholds held constant across conditions and normalized to total NeuN-positive cell number.

### Genome-wide off-target profiling identifies low-frequency editing at 13 sites

We performed unbiased genome-wide off-target profiling in two stages. UNCOVER-seq, which applies GUIDE-seq methodology with improved primer multiplexing and enzymatic fragmentation, identified 376 candidate off-target sites in Cas9-expressing HEK293T cells. These sites were subsequently validated via rhAmpSeq in SNP1+iA edited and unedited WT (Kolf 2.1J) and HD (ND41656) iPS cell lines (N=3)(Figure 7).

**Figure 7:**
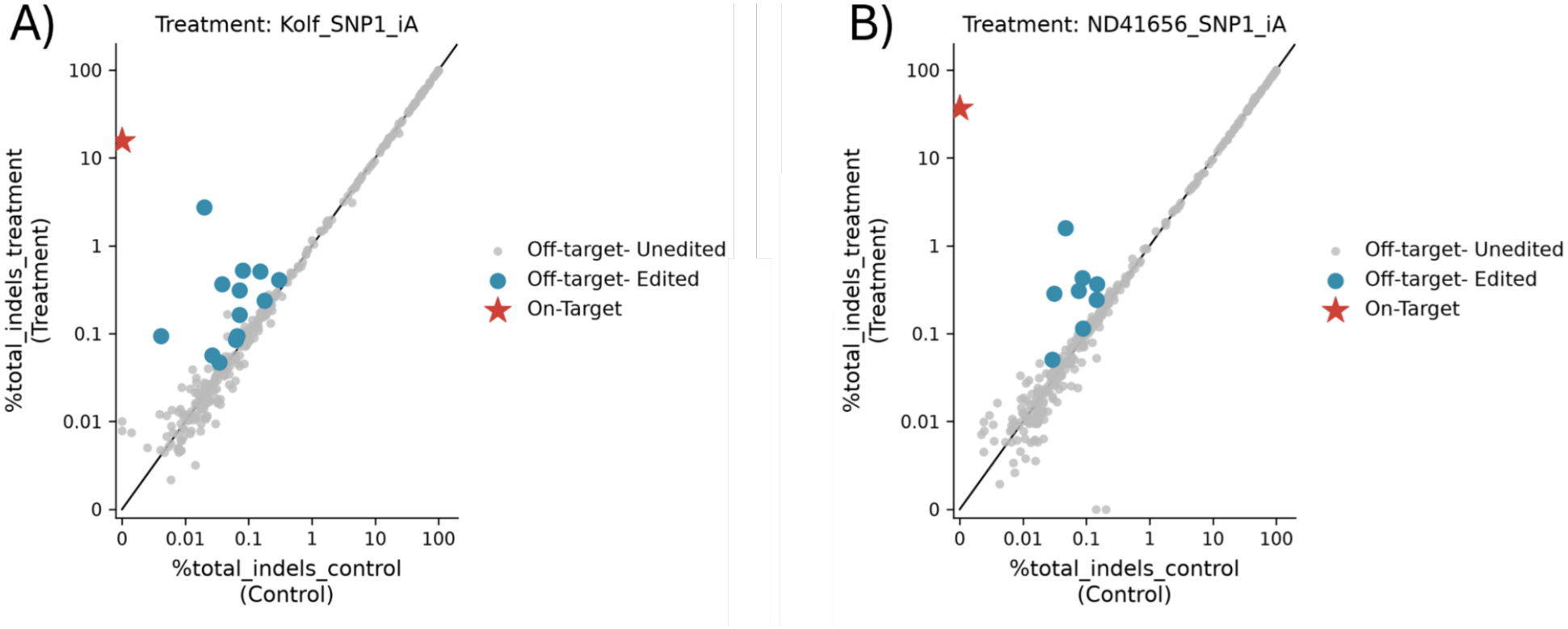
SNP1 + iA off-target editing is low at confirmed sites. Editing quantification at assays with >1,000x coverage for WT Kolf_SNP1_iA (A) and HD ND41656_SNP1_iA (B) iPSCs. Each dot represents a gRNA on/off-target with the average raw frequency of indels of the control (x-axis) and treatment (y-axis) plotted. Gray dots indicate sites with no statistical significance while blue dots indicate significant sites (p adj<0.05). The on-target site for the gRNA is displayed as a red star.

Editing above background was identified in 8 sites in HD cells, and those same 8 plus 5 new sites in the WT cells. At all but 1 site per line, editing was below 0.5%, with means of 0.32% in HD and 0.34% in WT cells. That exception was an intergenic locus on chromosome 6 (2.64% in WT and 1.5% in HD cells), and it was also the top ranked site by UNCOVER-seq. In WT cells, 9 out of the 13 confirmed sites were in genes (one exon, seven introns, and one long noncoding RNA), and in HD cells 5 of 8 were in genes (one exon and four introns). The exonic site was CPXM2 (0.4% in WT and 0.2% in HD) and the rest were introns (Table 1). No translocations were detected between the on-target and off-target sites in either line.

**Table 1:** Off-target sites with confirmed editing after SNP1 + iA RNP delivery. Mean editing in WT (Kolf 2.1J) or HD (ND41656) iPSCs across three replicates, %. N.S., not significant. Classification criteria: Tier 1: MAR of at least “High” AND Annotation includes “exon”, OR Levenshtein distance=0. Tier 2: Consensus between at least 2 biological replicates and annotation includes “exon”. Tier 3: Annotation includes “exon” OR MAR of at least “High” OR >1% Average % On-target UMI Reads OR consensus between at least 2 biological replicates.

| **Site Name** | **Gene** | **Annotation** | **Kolf-Edited-Avg** | **ND41656-Edited-Avg** |
|---|---|---|---|---|
| **iA_Tier3_1** | **none** | **Intergenic** | **2.64%** | **1.50%** |
| **iA_Tier2_5** | **CPXM2** | **Exon** | **0.42%** | **0.18%** |
| **iA_Tier3_4** | **CDK18** | **Intron** | **0.24%** | **0.34%** |
| **SNP1_Tier3_4587** | **DBN1** | **Intron** | **0.34%** | **0.22%** |
| **iA_Tier3_6** | **ATP2A3** | **Intron** | **0.31%** | **0.25%** |
| **iA_Tier3_3__iA_Tier6_3295** | **TMCC3** | **Intron** | **0.08%** | **N.S.** |
| **iA_Tier3_11** | **LINC02774** | **Other** | **0.07%** | **N.S.** |
| **SNP1_Tier3_4679** | **none** | **Intergenic** | **0.06%** | **N.S.** |
| **iA_Tier3_36** | **none** | **Intergenic** | **0.08%** | **0.04%** |
| **iA_Tier3_13** | **none** | **Intergenic** | **0.08%** | **0.03%** |
| **iA_Tier3_9** | **GUCD1** | **Intron** | **0.04%** | **N.S.** |
| **iA_Tier3_21** | **ATP2B2** | **Intron** | **0.01%** | **0.03%** |
| **iA_Tier3_38** | **FGFR4** | **Intron** | **0.02%** | **N.S.** |

Notably, SNP1 and iA were not the lowest-burden off-target candidates by computational prediction, yet experimental profiling *in vitro* confirmed editing above background at only 13 sites with a mean of 0.34%. This reaffirms that *in silico* prediction is an imperfect proxy for measured off-target activity, and supports selecting lead guides on efficiency and validating empirically.

There are several limitations to this approach which could result in off-target sites being missed. First, IDT classifies a site only with at least 1,000x coverage in every replicate, which is a threshold met by 79.9% of Tier 1, 84% of Tier 2, and 93.8% of Tier 3 sites. Amplicons that did not meet this requirement were disproportionately GC-rich, a known difficulty across many amplification-based methods. Second, sensitivity is dependent on depth, and classification requires coverage of at least 5x the observed editing frequency (for example, detecting editing at 0.1% requires 5000x). In a reference mixture, rhAmpSeq recovered variants present at 0.5 in 96% of cases at 10000x but variants present at 0.1% in only 36% (Table S2). Off-target editing at/below 0.1% would therefore frequently be missed. Third, the SNP1 on-target amplicon amplified poorly (46–985 reads per edited sample and almost none in controls), so rhAmpSeq was unable to reliably quantify SNP1 editing. The iA site was edited in 73–98% of reads in edited samples versus 0–1.7% in controls, whereas ddPCR measured 22.52% total dual-cut excisions, suggesting that most iA cuts occurred without a paired SNP1 cut (Figure 4E). This also limits translocation detection, which depends on amplification from the on-target primers; translocations involving the poorly amplified SNP1 site couldn’t be reliably assessed. Therefore, absence of detected translocations thus applies only to events that could be amplified.

### RNP Delivery Achieves *in vivo* mHTT DNA Excision in R6/2 Striatum

Having established the strategy *in vitro*, we asked whether the same pair could complete a two-cut excision in adult striatal tissue. The R6/2 transgene contains two SNP1 target sites, one upstream and one downstream of iA, therefore primers flanking all three potential cut sites will capture distinct products, each associated with a specific editing outcome: SNP1_nat_–iA, SNP1_nat_–SNP1_dup_, iA–SNP1_dup_, and unedited. The former two are the larger excision products and are more easily distinguishable on a PCR gel compared to the iA–SNP1_dup_ excision outcome, which removes only a short segment and cannot be resolved from the unedited amplicon.

Intrastriatal delivery of SNP1 + iA RNP produced both of the resolvable excision products in microdissected striatal genomic DNA from treated R6/2 mice, and both were absent from R6/2 mice receiving nontargeting (Ai9) RNP (Figure 8). A product of ∼8 kb was present at comparable intensity in all lanes (including controls) and is therefore not treatment dependent; its identity was not determined. Two-cut excision at this locus therefore occurs in the adult striatum following direct delivery of a preassembled protein and guide complex (RNP), without a viral vector or sustained nuclease expression.

**Figure 8:**
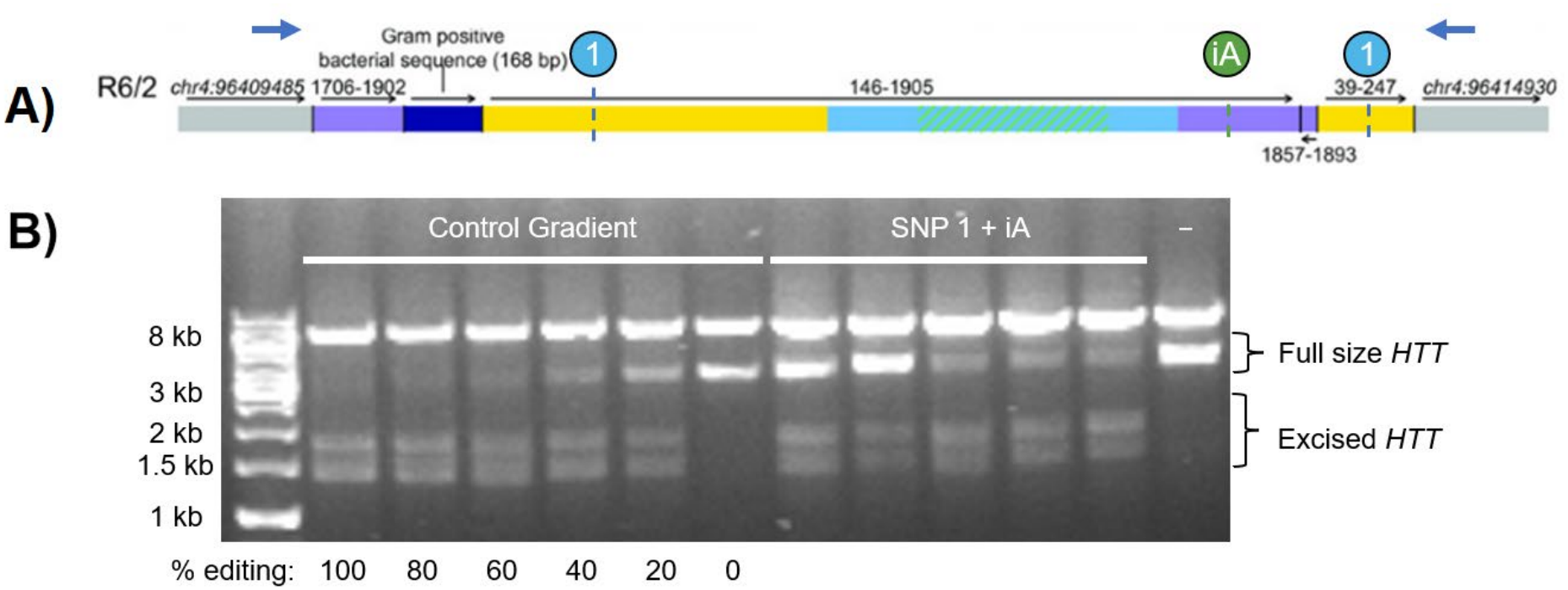
SNP1 + iA RNP delivery produces the expected excision products in R6/2 striatum. A) Schematic of the R6/2 model mouse transgene, illustrating the SNP1 + iA cut sites and flanking PCR primers, adapted from Fang *et al*.^32^ and Monteys *et al*.^33^ B) PCR analysis of genomic DNA from microdissected striatal tissue of R6/2 mice receiving intrastriatal SNP1 + iA RNP or nontargeting (Ai9) RNP (-). Because shorter amplicons amplify more efficiently than longer amplicons, band intensity here does not correlate with reported editing efficiency. The control gradient was created by pre-mixing DNA sourced from SNP1 + iA RNP edited and unedited R6/2 fibroblasts, showing this directly; excision products remain detectable at low edited input. Each lane outside of the control gradient represents one animal.

The gel thus establishes that excision occurred, but cannot quantify it. Inversion of the excised fragment preserves the length of the amplicon and is not distinguishable from unedited alleles by size, so inversion and excision products may be assessed by separate orientation-specific ddPCR.

Like the *in vitro* studies, the editing signal detected from bulk striatal tissue likely underestimates the true neuronal editing rate. The mouse brain contains a 3:1 glia to neuron ratio^36^, therefore the therapeutically relevant medium spiny neuron population represents a minority of cells in bulk tissue assays, diluting the neuronal excision product accordingly.

Systematic evaluation of this delivery format *in vivo*, including tolerability and dose optimization, is ongoing and is not reported here. Because RNP delivery is transient by design, achieving durable editor exposure from a single administration requires a viral vector, which we next addressed using a dual-vector AAV system.

We then delivered the same guide pair as a dual-vector AAV system via the RecV1 capsid, with one vector encoding SpCas9, and a second encoding a gRNA cassette containing both guides (Figure 9). This also produced the expected excision product in striatal genomic DNA, absent from nontargeting (Ai9) controls. The band intensity relative to the full-length *HTT* amplicon suggests that editing efficiency is modest compared to the *in vitro* results; since bulk striatal tissue contains a majority of non-neuronal cells, this measurement is a lower bound on the neuronal editing rate rather than a direct estimate.

**Figure 9:**
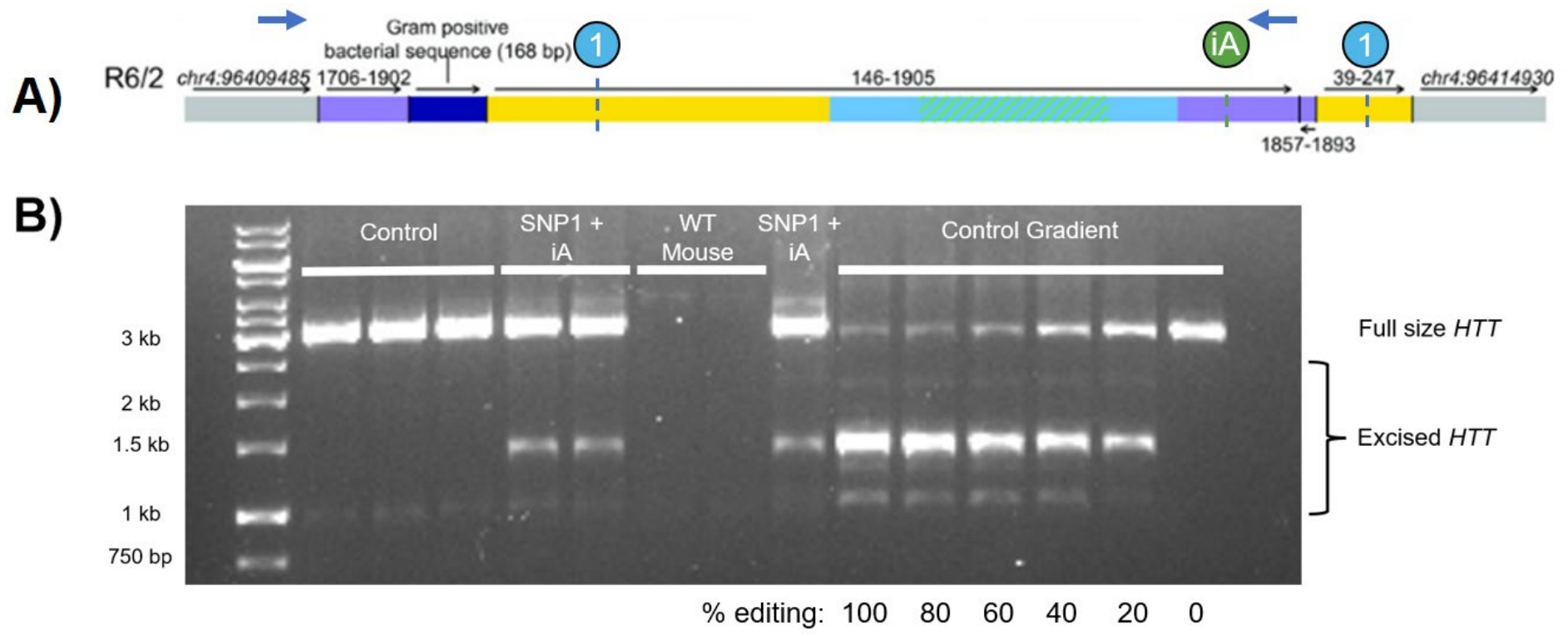
Dual-vector RecV1 AAV-CRISPR produces m*HTT* DNA excision in R6/2 striatum. A) Schematic of the R6/2 model mouse transgene, illustrating the SNP1 + iA cut sites and flanking PCR primers, adapted from Fang *et al*.^32^ and Monteys *et al*.^33^ In this cohort, the reverse primer was positioned between iA and SNP1_dup_, restricting the amplicon to a single cut pair and producing only two products. B) PCR analysis of genomic DNA from microdissected striatal tissue of untreated WT or R6/2 mice receiving intrastriatal SNP1 + iA AAV or control (nontargeting, Ai9) AAV. Control gradient was created by pre-mixing DNA sourced from SNP1 + iA RNP edited and unedited R6/2 fibroblasts. Each lane outside of the control gradient represents one animal.

ddPCR quantified editing outcomes in microdissected striatal tissue from R6/2 mice receiving dual-vector AAV. Total editing across all six outcomes was 4.76 ± 0.66% of total alleles (N=3, Table 2) against 0.16% in an animal receiving non-targeting vector (Ai9). Because the transgene is hemizygous while the *Actb* reference gene is present as two copies (diploid genome), the theoretical maximum should be 50%, corresponding to the modification of approximately 9.5% of transgene copies in bulk striatal tissue. However, accounting for the 3:1 glia:neuron ratio in the mouse striatum, and because our vector contains a neuron-tropic capsid, editing observed in bulk tissue underestimates the rate in the target population. If editing was predominantly in neurons, the frequency observed would correspond to modification in roughly 38% of transgene copies in those cells (see PMID 1214057 - link). Assessment of transduction efficiency and SpCas9 expression in treated tissue is ongoing.

**Table 2.** Editing outcomes in R6/2 striatum after dual-vector AAV delivery of SNP1 + iA. Values are the mean percentage of total alleles across three animals (each normalized to Actb).

| Editing Outcome | Mean (%) | S.D. | Effect on transgene |
|---|---|---|---|
| SNP1<sub>nat</sub>–iA excision | 0.57 | 0.09 | Removes exon 1 and the CAG repeat |
| SNP1<sub>nat</sub>–iA inversion | 0.34 | 0.14 | Inverts exon 1 and the CAG repeat |
| SNP1<sub>nat</sub>–SNP1<sub>dup</sub> excision | 2.43 | 0.32 | Removes exon 1, the CAG repeat, and intron 1 |
| SNP1<sub>nat</sub>–SNP1<sub>dup</sub> inversion | 0.92 | 0.09 | Inverts exon 1, the CAG repeat, and intron 1 |
| iA<sub>t</sub>–SNP1<sub>dup</sub> excision | 0.08 | 0.03 | Removes intron 1; retains exon 1 and the CAG repeat |
| iA<sub>t</sub>–SNP1<sub>dup</sub> inversion | 0.40 | 0.09 | Inverts intron 1; retains exon 1 and the CAG repeat |
| Total | 4.76 | 0.66 |  |
| Nontargeting control (Ai9) | 0.16 | – |  |
| Cerebellum, treated | 0.07 | – |  |

Editing was confined to the infusion site. In the mouse with the highest striatal editing, cerebellar tissue from the same mouse returned 0.07%, indistinguishable from the non-targeting control, indicating that excision products arise from locally delivered vector instead of systemic distribution. The distribution of outcomes matched that observed in R6/2 neural stem cells; excision between SNP1_nat_ and SNP1_dup_ was the most frequent single outcome, followed by its corresponding inversion. Excision between SNP1_nat_ and iA, the intended product, accounted for 0.57% ± 0.09% (Table S6). The two iA–SNP1_dup_ outcomes, which leave exon 1 and the CAG repeat intact, were the least frequent; the iA–SNP1_dup_ excision assay returned 0.12% in the non-targeting (Ai9) control, suggesting that this outcome was not reliably detected in the treated animals, although the same assay can distinguish between treated and untreated R6/2 neural stem cells.

## Discussion

This work extends SNP-based allele-selective editing of *HTT* in two directions. Shin and colleagues demonstrated that PAM-altering SNPs could enable selective cleavage of the mutant allele^16^ but required two specific SNPs to be in *cis*, restricting patient eligibility. Monteys and colleagues removed that limitation by pairing one SNP-dependent cut with a non allele-selective intronic cut^33^. Neither strategy transfers to the R6/2 mouse, because rearrangement during transgene integration left only a 128 bp usable fragment of intron 1^29,31^. By designing intronic guides within that window that also target the human gene, we identified a single pair that can be evaluated in patient cells and in the most prevalent HD model, whose disease course permits the assessment of phenotypic rescue within months instead of a year.

Selectivity did not cost us potency. SNP1 + iA reduced mHTT protein comparably to the non-selective GGG approach adapted from Ekman and colleagues,^34^ and comparable to the non-selective SNP2 pairings in the same cells. Given WT HTT’s essential role in vesicle transport^37^, autophagy^38^, transcriptional regulation^39^ and brain derived neurotrophic factor production^40^, loss of WT HTT is likely deleterious. The inversion assay suggests that the SNP1-dependent cut occurs only on the (mutant) allele creating the PAM-creating variant, but the mutant-specific antibody and HTRF assay do not report WT HTT. Direct confirmation of WT protein preservation requires an assay that resolves the two proteins simultaneously.

Dual cutting produced both excision and inversion outcomes in patient cells, with excision occurring at roughly 4 times the frequency of inversion, consistent with excisions being kinetically preferred. Both editing outcomes disrupt the reading frame and prevent the expression of full-length mHTT, so both are considered productive. Quantifying them separately is important because inversions preserve amplicon length, making them invisible to a size-based assay, which is why orientation-specific ddPCR was used over gel densitometry.

Off-target data illustrates the gap between prediction and measurement in both directions; Cas-OFFinder predicted no single-mismatch sites for any candidate, yet unbiased nomination via UNCOVER-seq identified 376 candidates and rhAmpSeq confirmed low-frequency editing at 13. Conversely, the guides with the lowest predicted off-target burden were not those selected, and the selected pair (SNP1 + iA) regardless produced a mean cumulative off-target frequency of 0.34%, which is consistent with therapeutic guides advancing towards trials for sickle cell disease and HIV. These measurements have an inherent floor: editing at or below 0.1% would typically go undetected at the depth achieved by rhAmpSeq, and GC-rich amplicons were disproportionately affected. Redesigned assays at those sites is a priority for follow-up.

The R6/2 mouse model also imposes its own constraints. The transgene encoding exon 1 is hemizygous instead of heterozygous, and contains a duplicated SNP1 site that allows SNP1 to cut twice. Editing in R6/2 therefore cannot solely establish allele selectivity, which is why it was assessed in heterozygous HD patient cells instead. R6/2 mice also decline rapidly (motor deficits by 4–6 weeks, and dramatically reduced lifespan (12–16 weeks)^29^ which is a double-edged attribute because it narrows the window of time to conduct intervention studies. A surrogate knock-in line carrying a single intact copy of human *HTT* exon 1 with SNP1 and intron 1 is under development. Because it has one intact SNP1 site instead of the R6/2’s two, excision in the new model can only arise from a SNP1 + iA pair.

The *in vivo* results differentiate editing and delivery mechanisms. Two-cut excision at this locus occurs in the adult striatum through two independent delivery routes, establishing that editing is not restricted to solely dividing cells in culture. Delivery, instead of editing, sets the ceiling; RNP depends on direct intrastriatal convection enhanced delivery, spreading a short distance from the infusion site; systematic evaluation including dose optimization is ongoing. In the AAV arm, editing in striatal tissue was directly quantified via ddPCR; achieved editing frequency reflects delivery rather than any limitation of the guide pair. We make no claim about phenotypic efficacy; an efficacy study would be informative only once the editor is demonstrated to reach the target population at an adequate frequency.

## MATERIALS AND METHODS

### Cas9 Protein Purification

The *S. pyogenes* Cas9-tri nuclear localization sequence (triNLS) cysteine-free (0C) variant (C80S, C574S; Addgene #196244, Watertown, MA) was expressed and purified by the Wilson laboratory following established protocols. Purified Cas9 was concentrated to ∼50 µM in storage buffer (25 mM sodium phosphate pH 7.25; 150 mM NaCl, 10% glycerol) and stored at −80°C. 0C triNLS SpCas9 was also purchased separately from Aldevron (Fargo, ND).

### gRNA Design, Selection, and Off-target Assessment

SNP-dependent gRNA was adapted for use with SpCas9 from Monteys *et al.*^33^. Novel intronic gRNA targets for knock-out were identified using CHOPCHOP^41^ in the hg38 (homo sapiens) genome. Off-targets were initially assessed *in silico* for both human and mouse genomes using Cas-OFFinder^42^. *In vitro* off-target assessment (UNCOVER-seq and rhAmp-seq) was performed by IDT (Coralville, IA).

### *In Vitro* RNP Manufacture

The S. pyogenes unpaired guides (gRNA) were purchased with standard chemical modifications from IDT (Coralville, IA) or Synthego (Redwood City, CA) and resuspended in diethyl pyrocarbonate (DEPC)-treated water. Spacer sequences and PAM for each gRNA are listed in Table S3. gRNA stocks (100 µM) were diluted to a final concentration of 30 µM in 1× Folding Buffer (10× folding buffer: 200 mM HEPES-NaOH pH 7.5, 1.5 M NaCl). gRNAs were denatured at 95°C for 5 min and allowed to gradually cool to room temperature (RT) (∼25 min). The Cas9 protein was diluted to 20 µM in 1× GF buffer supplemented with 200 mM trehalose (20mM HEPES-NaOH pH 7.5, 150 mM NaCl), and MgCl₂ was added fresh to 2 mM immediately before use, yielding a final concentration of 1 mM upon RNP complex formation. For RNP complex formation, folded gRNA and diluted Cas9 were combined at a 1:1 volume ratio, corresponding to a 1.5:1 molar ratio (gRNA:Cas9) and yielding a final RNP concentration of 10 µM based on Cas9 protein. Cas9 was added slowly into gRNA with gentle mixing, and was incubated at 37°C for 10 minutes before being maintained at RT for immediate use, placed on ice for short-term handling, or flash-frozen for storage at -80°C.

### *In Vivo* RNP Manufacture

CRISPR protein and guide RNAs were combined in RNP buffer containing 20 mM HEPES, pH 7.4, 150 mM NaCl, 200 mM trehalose and 2 mM MgCl_2_. DMSO-solubilized DEC linker (PNC-DS-PEG TCO) was added after RNP assembly at an 80:1 linker:RNP molar ratio. Samples were mixed at approximately 300 rpm for 4 h at 22°C, cooled to 4°C and washed three times in 50 kDa molecular weight cutoff (MWCO) Amicon centrifugal filter devices. Tetrazine-bearing peptides were mixed with dilution buffer and linker-modified RNP and reacted for 1 h at 22°C. Samples were used immediately or flash-frozen at −80°C and thawed at room temperature. Formulations included amphiphilic peptide P55 and the neuron-targeting peptide TET1/T1. See our pre-print on PERCEPT for additional details: bit.ly/PERCEPTpre

### Neurosphere (Neural Stem Cell) *in vivo* Extraction and Differentiation

Primary neurospheres containing neural stem cells and their derivatives were isolated from the subventricular zone (SVZ) of a 160Q R6/2 mouse using the neurosphere technique^43^. Briefly, the SVZ was manually dissected and enzymatically digested prior to exposure to growth factors (EGF and FGF2). Within 10–30 days, neurospheres formed and were passaged several more times to establish a line. Neurospheres contain stem cells, differentiating progenitors, and even terminally differentiated neurons and glia. When growth factors are removed from the media, neurospheres differentiate into the three CNS lineages (neurons, oligodendrocytes, astrocytes) within 1–2 weeks.

### Neurosphere Electroporation

R6/2 neurospheres were dissociated with trypsin, washed twice in cold DPBS, and electroporated at 100,000 cells per condition with the P3 Primary Cell 96-well Nucleofector Kit and EH-100 program (Lonza, Basel, Switzerland). Each condition was run in hexuplicate and plated into 6-well plates (Corning, Corning, NY) in Neurocult complete medium (STEMCELL Technologies, Vancouver, Canada).

### Fibroblast Isolation

Primary fibroblasts were isolated from both 120Q and 160Q R6/2 mice according to an established protocol^44^. Briefly, R6/2 mice were humanely euthanized, and ears were diced and digested in collagenase D (Roche, Basel, Switzerland)–pronase (Neta Scientific, Hainesport, NJ) for 90 min at 37°C. Tissue was strained through a 70 µm filter, and cells were cultured in RPMI 1640 (Thermo Fisher Scientific, Waltham, MA) with 10% FCS, 50 µM 2-mercaptoethanol, 100 µM asparagine, 2 mM glutamine, and 1% penicillin-streptomycin. Primary fibroblasts (passage 3) were expanded in T75 flasks and electroporated (150,000 cells/condition) using the P4 Primary Cell 96-well Nucleofector Kit and CA-137 program (Lonza, Basel, Switzerland). Post-electroporation, cells were split into two replicates per condition in 96-well plates. Genomic DNA was extracted ≥2 days post-editing with QuickExtract buffer (VWR, Radnor, PA) by incubating 10 min at room temperature, 20 min at 65°C, and 20 min at 95°C.

### iPSC Culture and Electroporation

Two human iPSC lines were used: the Kolf 2.1J wild type line (The Jackson Laboratory, Bar Harbor, ME) and the HD patient line ND41656 (NINDS Human Cell and Data Repository). Both lines were maintained on Matrigel (Corning, Corning, NY) at a final 1:20 dilution in mTesr Plus with supplement (STEMCELL Technologies, Vancouver, Canada), confirmed free of mycoplasma by regular testing and karyotypically normal (per vendor notes).

Cells were electroporated at 150,000 to 1×10^6^ cells/condition using the P3 Primary Cell 96-well Nucleofector Kit and CA-137 or EH-100 programs (Lonza, Basel, Switzerland). Each condition was split into two replicates in 6-well and 96-well plates. Genomic DNA, RNA, and protein were extracted ≥2 days post-editing using, as appropriate: QuickExtract Buffer (VWR, Radnor, PA; 10 min at room temperature, 20 min at 65°C, 20 min at 95°C) for DNA; Buffer RLT with 2-mercaptoethanol from the AllPrep kit (Qiagen, Hilden, Germany) for DNA, RNA, and protein; RIPA buffer (Thermo Fisher Scientific, Waltham, MA) with Halt protease inhibitor for protein; and Revvity soluble mHTT lysis buffer #2 with blocking buffer (Revvity, Waltham, MA) and Halt protease inhibitor for HTRF.

### HTRF mHTT Quantification

Soluble mutant HTT was quantified using the HTRF mutant huntingtin detection kit (Revvity, Waltman, MA, Catalog #64HTTMPEG). Cells were washed with PBS 1× (−/−) and provided lysis buffer supplemented with protease inhibitors (including added Halt Protease inhibitor, Thermo Scientific) was added to each well. Lysates were processed according to standard Revvity protocol. Total protein was determined by BCA assay (Thermo Fisher Scientific, Waltham, MA) and this quantity was used to normalize results produced.

### Immunocytochemistry

R6/2 neurospheres were electroporated and differentiated in 8-well cuvettes (Nunc-Tek, Millipore Sigma, Burlington, MA), for ≥2 days. Media was replaced with 4% PFA for 10-15 minutes, and wells were washed with 1× PBS prior to being treated with permeabilization reagent (0.1% Triton X-100 in PBS) for 10 mins at room temperature (RT). After a PBS wash, wells received blocking solution (3% BSA in 1× TBST) for 1 hour at RT. Wells then received 1:100 mouse anti-mHTT (Millipore Sigma, MAB5374) and 1:1000 rabbit anti-NeuN (EMD Millipore, Burlington, MA, ABN78) at 4°C overnight. After 3 TBST washes, secondary antibodies (AlexaFluor 488 donkey anti-mouse and 594 donkey anti-rabbit (Invitrogen, Carlsbad, CA) were added with DAPI at a 1:1 ratio then incubated in the dark at RT for 1 hour. Finally, wells were washed 3× with TBST prior to the walls’ removal and the addition of fluoromount (Southern Biotech, Birmingham, AL) and a glass cover slip (24×60mm #1, VWR). Slides were sealed with clear nail polish (Fisher Scientific (Hampton, NH) and imaged on a confocal microscope (STELLARIS, Leica Microsystems, Wetzlar, Germany) at 10×, 20×, and 100×.

### Image Analysis

Confocal images were analyzed using a custom batch-processing macro written in Fiji (ImageJ). Each channel was maximum-intensity Z-projected and segmented by applying a fixed raw intensity threshold held constant across all conditions and all images (109 for mHTT, 120 for NeuN). Objects were counted with Analyze Particles, using a size filter of (1 to infinity) pixels for mHTT puncta and 2–200 pixels for NeuN-positive cells, with particles touching the image edge excluded. mHTT puncta counts were normalized to the number of NeuN-positive cells in the same field. Puncta and cells were counted independently within their respective channels, and puncta were not required to colocalize with NeuN signal. Identical acquisition settings and identical segmentation parameters were applied across all conditions within an experiment.

### Statistical Analysis

All statistical analyses were performed in GraphPad Prism (Boston, MA). Unless stated otherwise, n refers to independent biological replicates, defined as separate electroporations performed on different days; technical replicates within an experiment were averaged before analysis. Data are presented as mean ± SD unless otherwise noted, with individual data points shown. Significance is indicated as * p < 0.05, ** p < 0.01, *** p < 0.001, **** p < 0.0001. For off-target analysis, sites were called as edited when the editing frequency exceeded 0.01% and differed from control by a negative binomial model with a Wald test (p < 0.05); translocations were assessed by a one-tailed hypergeometric test with multiple-testing correction (p < 0.01).

### Western Blot

Homogenized human HD or WT iPS cells electroporated with 100 pmol of paired excision RNP, control RNP, or water were lysed using RIPA lysis and extraction buffer (Thermo Fisher Scientific) containing Halt protease inhibitor (Thermo Fisher Scientific) for 30 min on ice and then centrifuged at 14,000 × g for 5 min at 4°C. Supernatants were collected, and protein concentration was determined using the Pierce BCA Protein Assay Kit (Thermo Fisher Scientific) before 20-40 μg protein was electrophoresed on a 4-20% precast gel (Mini-PROTEAN, Bio-Rad) by SDS-PAGE (60-100V for 1-2 hours) and transferred onto a Immun-Blot® Low Fluorescence PVDF Membrane (Biorad, Hercules, CA) in Pierce transfer buffer (Thermo Fisher Scientific) with 10% [v/v] methanol for 1 hour at 400 mA. Membranes were blocked with Intercept Blocking Buffer (LI-COR Biosciences, Lincoln, NE) for 1 hour and incubated overnight at 4°C with primary antibodies in blocking solution. The following primary antibodies were used: mouse anti-mHTT (Millipore Sigma, MAB5374) and rabbit anti-GAPDH (Cell Signaling Technology, # 2118S, Danvers, MA). Membranes were washed three times with TBST and incubated with both secondary LI-COR Rabbit Anti-Mouse IR800 (1:10,000) and Donkey Anti-Rabbit IR680 (1:10,000) in blocking solution for 1 h at room temperature. After three washes with TBST, blots were visualized using a Li-Cor Odyssey Imaging System. Band intensity was quantitated using ImageJ (FIJI), and mutant HTT protein was normalized to GAPDH control protein in each lane.

### PCR Analysis

Genomic DNA was extracted from edited cells (primary R6/2 fibroblasts and NSCs, HD and WT human iPSCs) ≥2 days post-editing with QuickExtract buffer (VWR) by incubating 10 min at room temperature, 20 min at 65°C, and 20 min at 95°C, and stored at −20°C prior to analysis. PCR amplification (primers provided in Table S5) was performed in 25 µL reactions containing Primestar GXL DNA polymerase (Takara Bio USA, San Jose, CA) and 2.5 µL genomic DNA. Thermocycler conditions were as follows: *Excision assay:* 95°C for 2 min; 33 cycles of 98°C for 15 s, 63°C for 15 s, 68°C for 3 min; followed by a final extension at 68°C for 2 min.

*Inversion assay:* 95°C for 2 min; 33 cycles of 98°C for 15 s, 63°C for 15 s, 68°C for 1 min; followed by a final extension at 68°C for 2 min.

PCR products were verified on a 1% agarose gel.

### Off-target Nomination and Confirmation (UNCOVER-seq and rhAmpSeq)

Off-target nomination by UNCOVER-seq and confirmation by rhAmpSeq were performed by IDT (Coralville, IA). UNCOVER-seq nomination was performed in HEK293T cells that constitutively express SpCas9, with transiently delivered guides. Because many amplicons were GC-rich, IDT optimized amplification with KOD Xtreme polymerase (Sigma Aldrich, St. Louis, MO), DMSO, and touchdown PCR. Genomic DNA was extracted from edited and unedited control iPSCs (N=3 per condition) with the Monarch Genomic DNA purification Kit (NEB, Ipswich, MA). Libraries were prepared by two rounds of multiplexed rhPCR, using target-specific primers in the first round and P5 and P7 Illumina adapter primers in the second, and sequenced on an Illumina platform (2 × 150). Indels were quantified with the rhAmpSeq CRISPR Analysis Tool. A site was called edited if coverage exceeded 1,000 in all samples, significant indels occurred at or next to the cut site, cumulative editing exceeded 0.01% treatment differed from control (negative binomial model with a Wald test, p < 0.05), and average coverage was at least 5 times the inverse of the observed editing frequency. Translocations were assessed in the on-target amplicon pool by a one-tailed hypergeometric test with multiple-testing correction (p < 0.01). Sites were ranked in tiers 1 to 3 by exon annotation, predicted pathogenicity, reproducibility, and similarity to the guide. More specific classification criteria: Tier 1: MAR of at least “High” AND Annotation includes “exon”, OR Levenshtein distance=0. Tier 2: Consensus between at least 2 biological replicates and annotation includes “exon”. Tier 3: Annotation includes “exon” OR MAR of at least “High” OR >1% Average % On-target UMI Reads OR consensus between at least 2 biological replicates.

### ddPCR

Genomic DNA (60 ng) from edited and control cells was analyzed by ddPCR on a QX600 system (Bio-Rad, Hercules, CA) using an HTT SNP1-iA excision assay and an inversion assay, each normalized to a reference gene (RPP30). Each 22 µL reaction contained 5.5 µL of 4× ddPCR Multiplex Supermix for Probes (Bio-Rad, Hercules, CA) to a final concentration of 1x, 1.1 µL of the FAM labeled target assay and 1.1 µL of the HEX labeled RPP30 reference gene assay, each to a final concentration of 900 nM per primer and 250 nM probe, 60 ng of purified genomic DNA, and nuclease-free water to volume. Restriction digest was not performed. Genomic DNA was quantified prior to assembly and diluted to 6–35 ng/µL. Reactions were vortexed for 15 seconds and centrifuged briefly to remove bubbles, and any unused wells (within an occupied column) were backfilled with 10 µL of 1x ddPCR Buffer Control and 10 µL of water.

For mouse tissue, six junction-specific assays were run in parallel to detect excisions and inversions between SNP1_nat_ and iA, SNP1_nat_ and SNP1_dup_, and between iA and SNP1_dup_. Each was normalized to a mouse *Actb* reference assay (Bio-Rad) in place of RPP30. Primer and probe sequences for all assays are provided in Table S5.

Droplets were generated on an automated generator using DG32 cartridges and Droplet Generation Oil for Probes, and the plate was quickly heat-sealed with pierceable foil on a PX1 plate sealer. Thermal cycling was performed on a PTC Tempo Deepwell thermal cycler with the reaction volume set to 40 µL and the ramp rate to 2°C/s:95°C for 10 min; 39 cycles of 94°C for 30s and 63°C for 1 min, 98°C for 10 min, and held at 4°C. Plates were equilibrated to room temperature and read within 3 days.

Data were analyzed in QX Manager Standard Edition using direct quantification. Wells with fewer than 10,000 accepted droplets were excluded. Thresholds were set on 1D and 2D amplitude plots with all wells of a given assay thresholded together, and were verified against the separation observed in the positive control and the absence of positive droplets in the no-template control. Target concentrations were normalized to RPP30 and are present at 2 copies per diploid genome. Because only one (mutant) *HTT* allele per cell is targetable, in SNP1-heterozygous and in hemizygous R6/2 cells, the theoretical maximum editing is 50%. Total editing was calculated as the summation of all measured editing outcomes; because each assay detects junctions as opposed to the integrity of the remaining sequence, alleles carrying an indel (at an uncut site) are included in these outcomes. Also, due to the possibility of a single allele carrying more than one detectable junction, the outcomes are not mutually exclusive for this calculation.

### AAV Vector Production and Purification

Recombinant AAV vectors were produced by triple transient transfection of HEK293T cells using a protocol adapted from Challis *et al*^45^. HEK293T cells were maintained in DMEM supplemented with 5% (v/v) FBS at 37°C and 5% CO₂ and were expanded through at least one passage after thawing before use. For each preparation, a confluent T-175 flask was split 1:3 into T-225 flasks at approximately 6 × 10⁴ cells/cm² in 45 mL of medium and transfected 24 h later at 80 to 90% confluency.

Each flask received 90 µg of total plasmid DNA comprising the pAAV transgene cassette, the RecV1 (LC.V1) capsid plasmid and the pHelper plasmid (pAdDeltaF6) at a 1:1:1 mass ratio, 30 µg each, complexed with Lipofectamine 3000 and P3000 reagent (180 µL each) in OptiMEM (Thermo Fisher Scientific, Waltham, MA). Plasmid DNA was combined with OptiMEM before addition of P3000 reagent, the DNA and lipid solutions were combined dropwise and incubated for 10 min at room temperature, and 5 mL of the resulting complex was added per flask for a final volume of 50 mL. Medium was replaced with 40 mL of fresh DMEM + 5% FBS 18–24 h after transfection. The SpCas9 vector and the dual-guide cassette vector were produced as separate preparations.

Vector was recovered from both the medium and the cells. Culture medium was collected 72 h after transfection and replaced with fresh medium, and at 120 h the remaining medium and cells were harvested and pooled with the 72 h fraction. Pooled material was clarified at 2,000 × g for 15 min at room temperature. The cell pellet was resuspended in 5 mL of SAN digestion buffer containing salt-active nuclease at 100 U/mL and incubated at 37°C for 1 h. Vector in the clarified medium was precipitated by addition of 40% PEG stock to a final concentration of 8%, incubated on ice at 4°C for 2 to 4 h, and pelleted at 4,000 × g for 30 min at 4°C. The PEG pellet was resuspended in 1 mL of SAN digestion buffer, combined with the cell lysate and incubated at 37°C for a further 30 min. PEG precipitation was repeated once on the recovered supernatant and the second pellet combined with the lysate. The combined lysate was clarified at 2,000 × g for 10 min followed by 3,000 × g for 15 min, and the supernatant retained.

Vector was purified on a discontinuous iodixanol gradient composed of 6 mL of 15%, 6 mL of 25%, 5 mL of 40% and 5 mL of 60% iodixanol, layered in order of increasing density in Quick-Seal tubes (Beckman Coulter, Brea, CA). Clarified lysate was layered above the 15% step, tubes were filled with SAN digestion buffer, balanced to within 10 mg, sealed, and centrifuged in a Type 70 Ti rotor at 350,000 × g (58,400 rpm) for 2 h 25 min at 18°C. Vector was collected from the 40/60% interface and the 40% step by needle puncture, taking 4.0 to 4.5 mL while avoiding the protein band at the 25/40% interface.

Collected vector was diluted into DPBS containing 0.001% Pluronic F-68, passed through a 0.22 µm syringe filter, and concentrated and buffer exchanged in an Amicon Ultra-15 centrifugal filter device (Millipore Sigma, Burlington, MA) at 3,000 × g, pre-rinsed with Pluronic F-68 in DPBS, through four total buffer exchanges, retaining 500 to 1,000 µL after the final spin. Concentrated vector was filter sterilized through a 0.22 µm filter and stored at 4°C for up to 3 months, or in single-use aliquots at −80°C. Freeze-thaw cycles were avoided.

### Small Animal Surgical Procedures

All mouse procedures complied with the Animal Welfare Act and NIH guidelines and were approved by the IACUC at The Ohio State University or University of California, Berkeley. R6/2 mice were group-housed on a 12-h light-dark cycle with ad libitum food and water; room temperature and humidity were 21 ± 2°C and 50–60%, respectively. Mice were anesthetized with 2% isoflurane (Baxter, Deerfield, IL), given subcutaneous meloxicam and buprenorphine (Buprenorphine ER-Lab, ZooPharm, Laramie, WY), and placed in a stereotaxic frame. A burr-hole was drilled at striatal coordinates relative to bregma (AP +0.8 mm; ML ±2.0 mm; DV −2.6 mm). A fused silica cannula (1-mm step) was used for unilateral CED; 5 µL of formulation or vehicle control (AAV diluent, Andelyn Biosciences, Columbus, OH) was infused at 1 µL/min using a microsyringe pump (World Precision Instruments, Sarasota, FL). The syringe remained in place for 2 min before removal. Incisions were closed with sutures or wound clips, and a topical antibiotic applied. Mice were kept at 37°C, Lubrifresh P.M. ointment (Major, Indianapolis, IN, USA, NDC 0904-6488-38) was applied to the eyes, and animals were monitored until recovery.

## SUPPLEMENTAL MATERIALS

**Table S1:** Nomination and confirmation of candidate off-target sites for SNP1 + iA gRNAs.

|  |
|---|
| Nominated by UNCOVER-seq<br>378 Sites<br>2 on-target, 376 off-target |
| Sequenced by rhAmpSeq<br>3 control and 3 treated replicates per site in WT and HD iPSCs<br>≥1000x coverage reached by 80%, 84%, and 94% of Tiers 1, 2, and 3 respectively |
| Screened against confirmation criteria:<br>Sufficient coverage in all samples (1000x)<br>Indels at/by the cut site<br>Cumulative editing > 0.01%,<br>Treated vs control p < 0.05<br>Coverage at least 5x the observed editing frequency |
| Confirmed off-target editing<br>13 sites in WT, 8 in HD<br>Mean: 0.34% and 0.32%. 0 translocations |

**Table S2:** rhAmpSeq analytical sensitivity.

| **Sensitivity of Confirmation Method at Variable Sequencing Depth on Known Mixture** |  |  |  |  |  |
| **% Indels** | **Coverage Depth** |  |  |  |  |
|  | **100000×** | **50000×** | **10000×** | **5000×** | **1000×** |
|---|---|---|---|---|---|
| 0.01 | 60.0 | 21.1 | 0.0 | 0.0 | 0.0 |
| 0.05 | 94.7 | 69.6 | 34.8 | 21.7 | 0.0 |
| 0.1 | 100.0 | 84.6 | 36.4 | 30.4 | 17.4 |
| 0.2 | 100.0 | 100.0 | 82.6 | 56.5 | 8.7 |
| 0.5 | 100.0 | 95.7 | 95.7 | 82.6 | 69.6 |
| 1 | 100.0 | 100.0 | 100.0 | 95.7 | 82.6 |

**Table S3:**
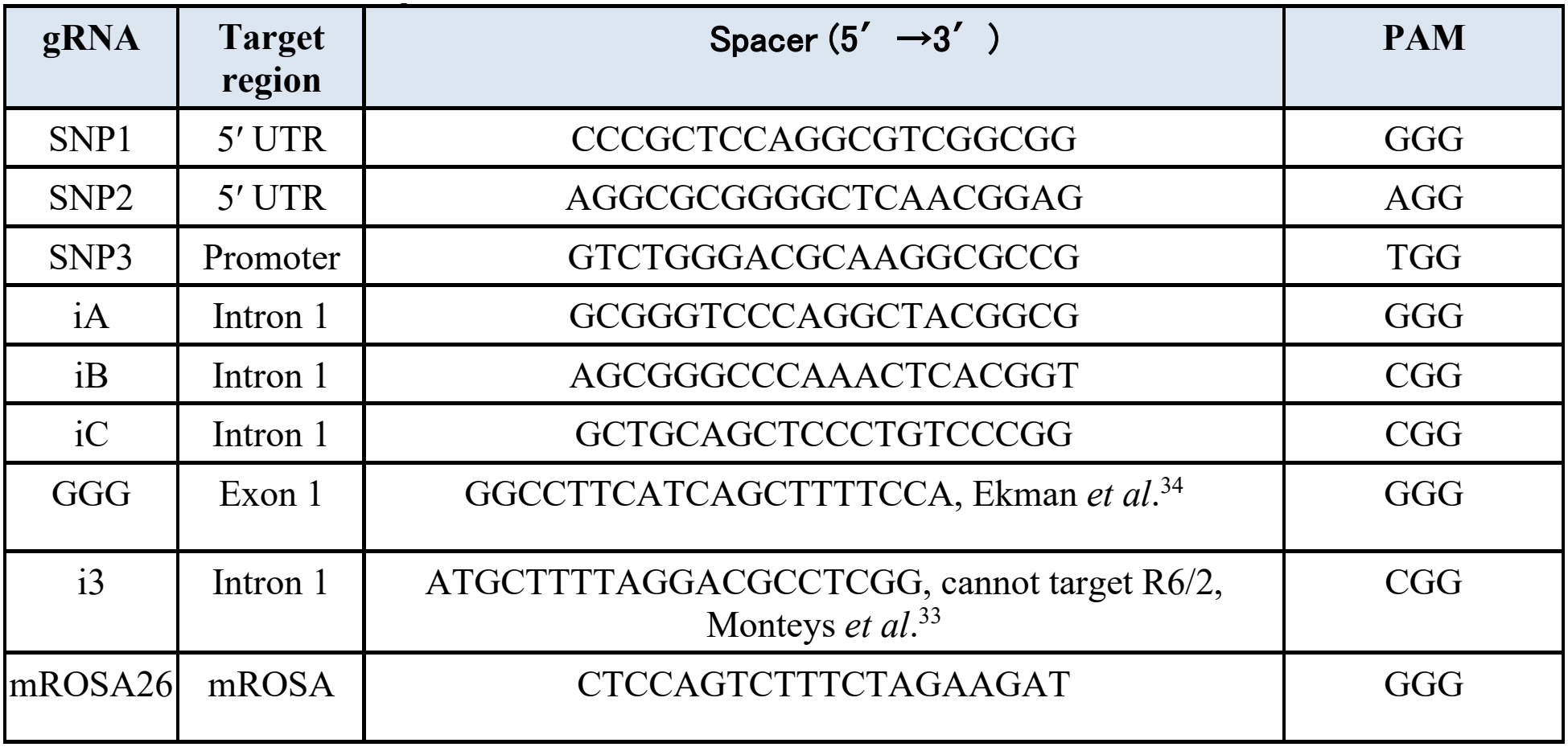
Guide RNA sequences.

**Table S4:**
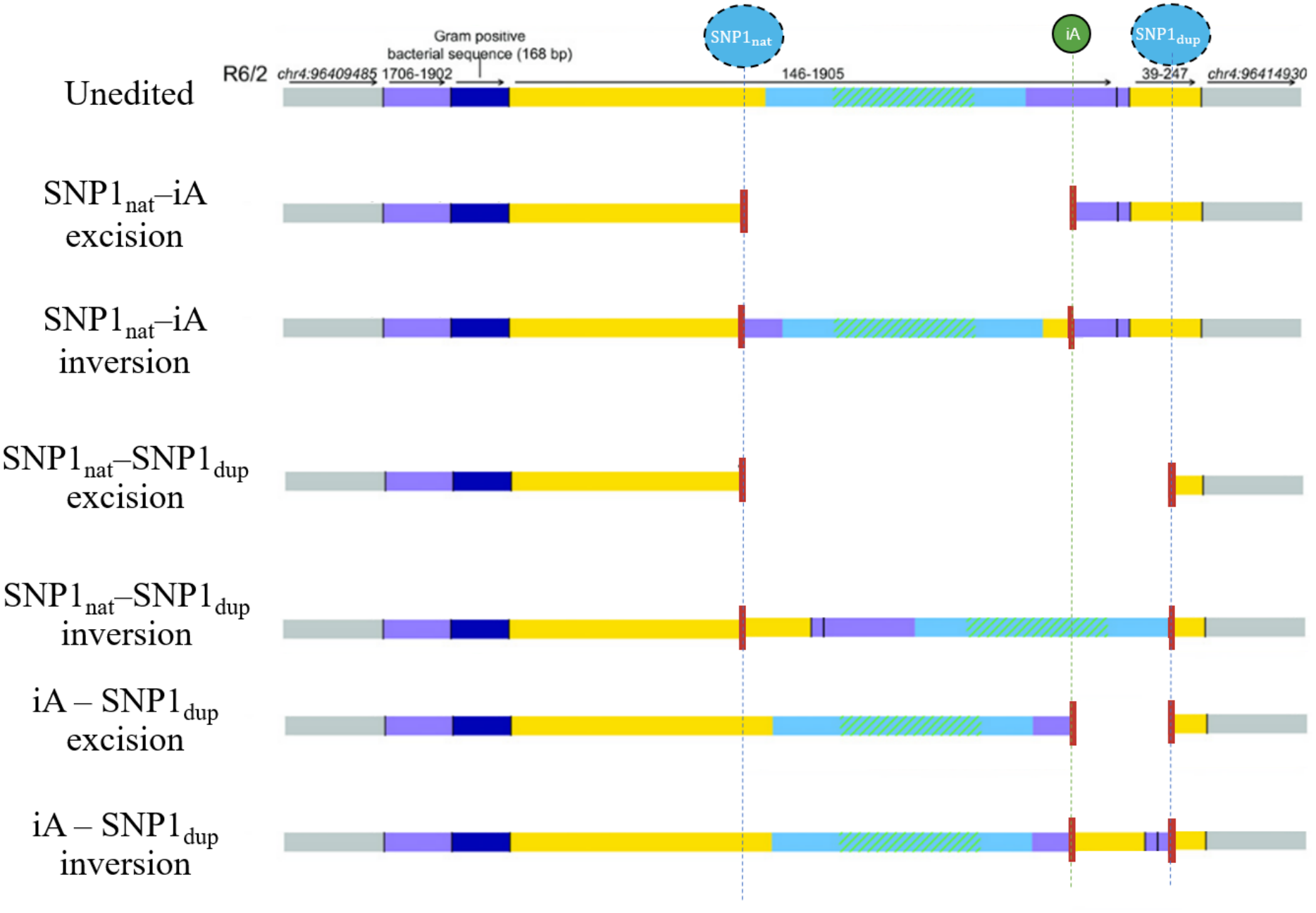
Major R6/2 editing outcomes.

**Table S5:**
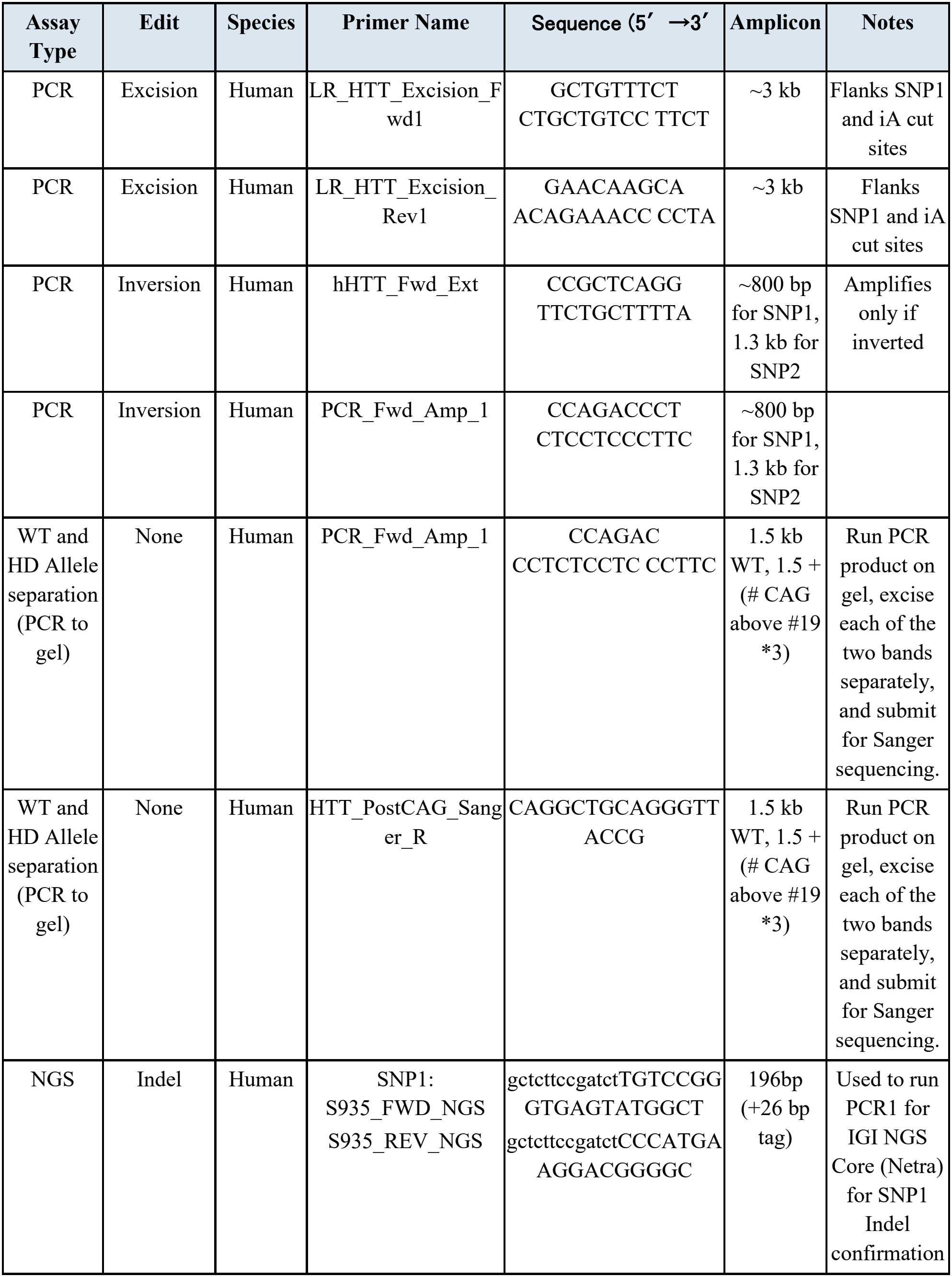
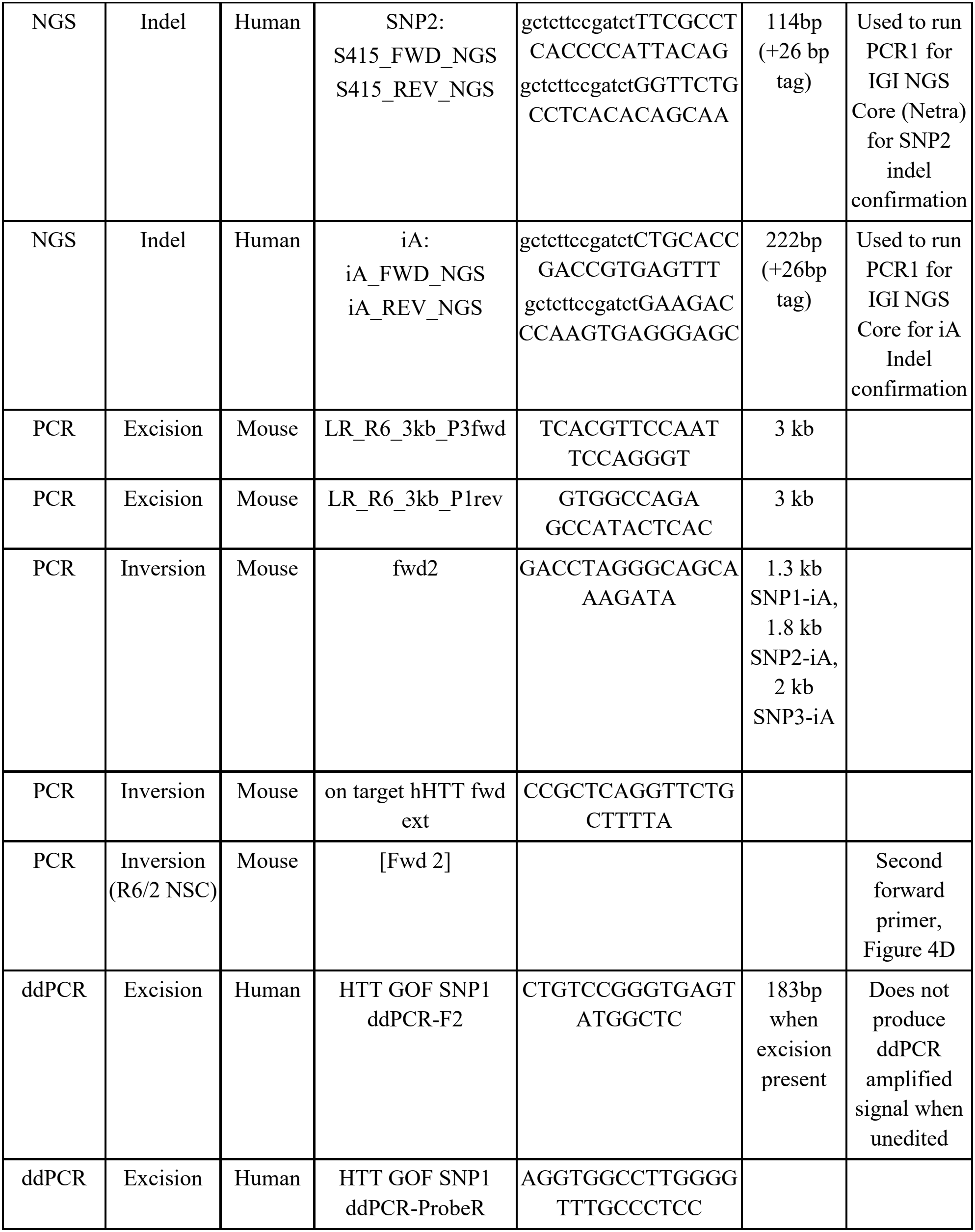
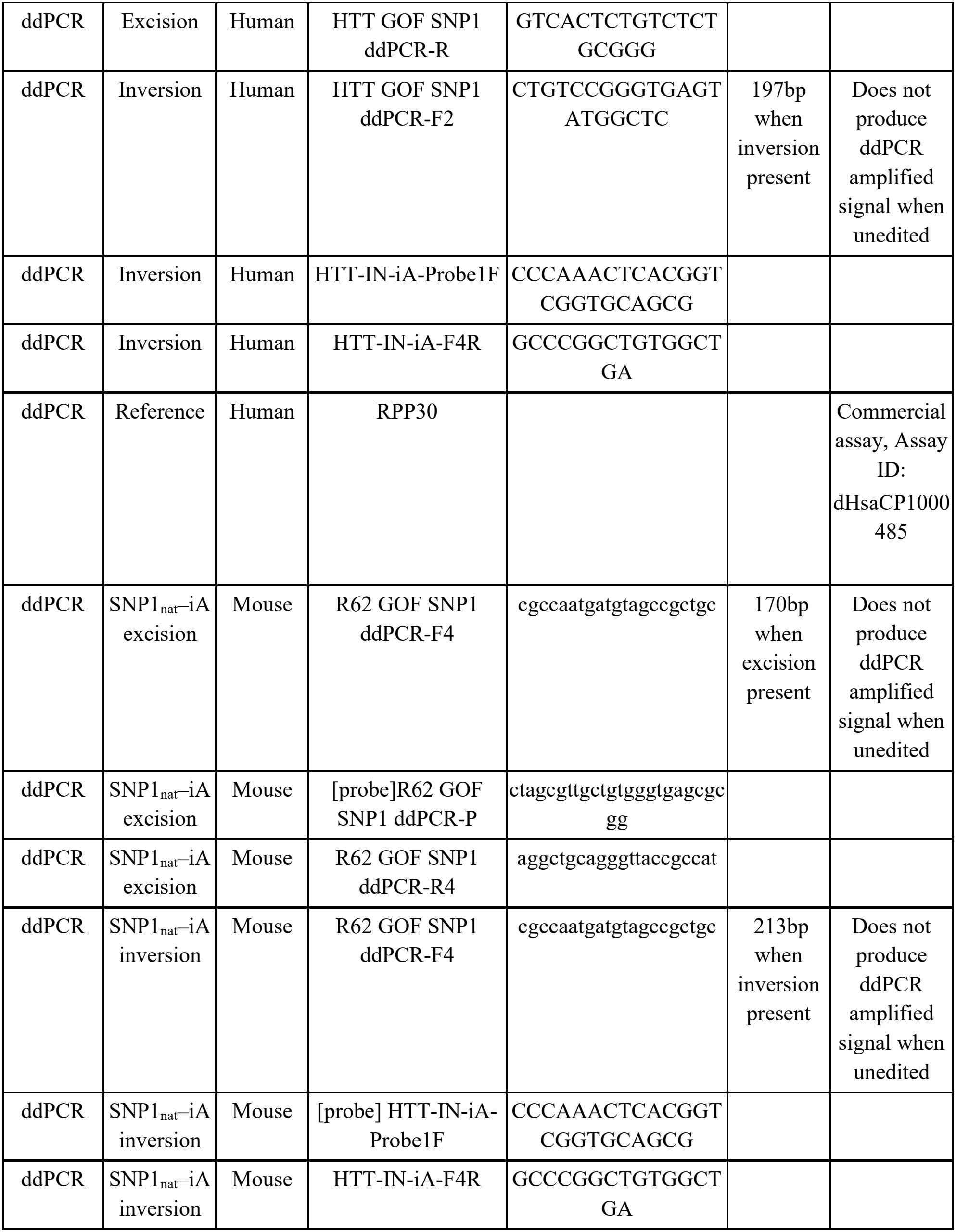
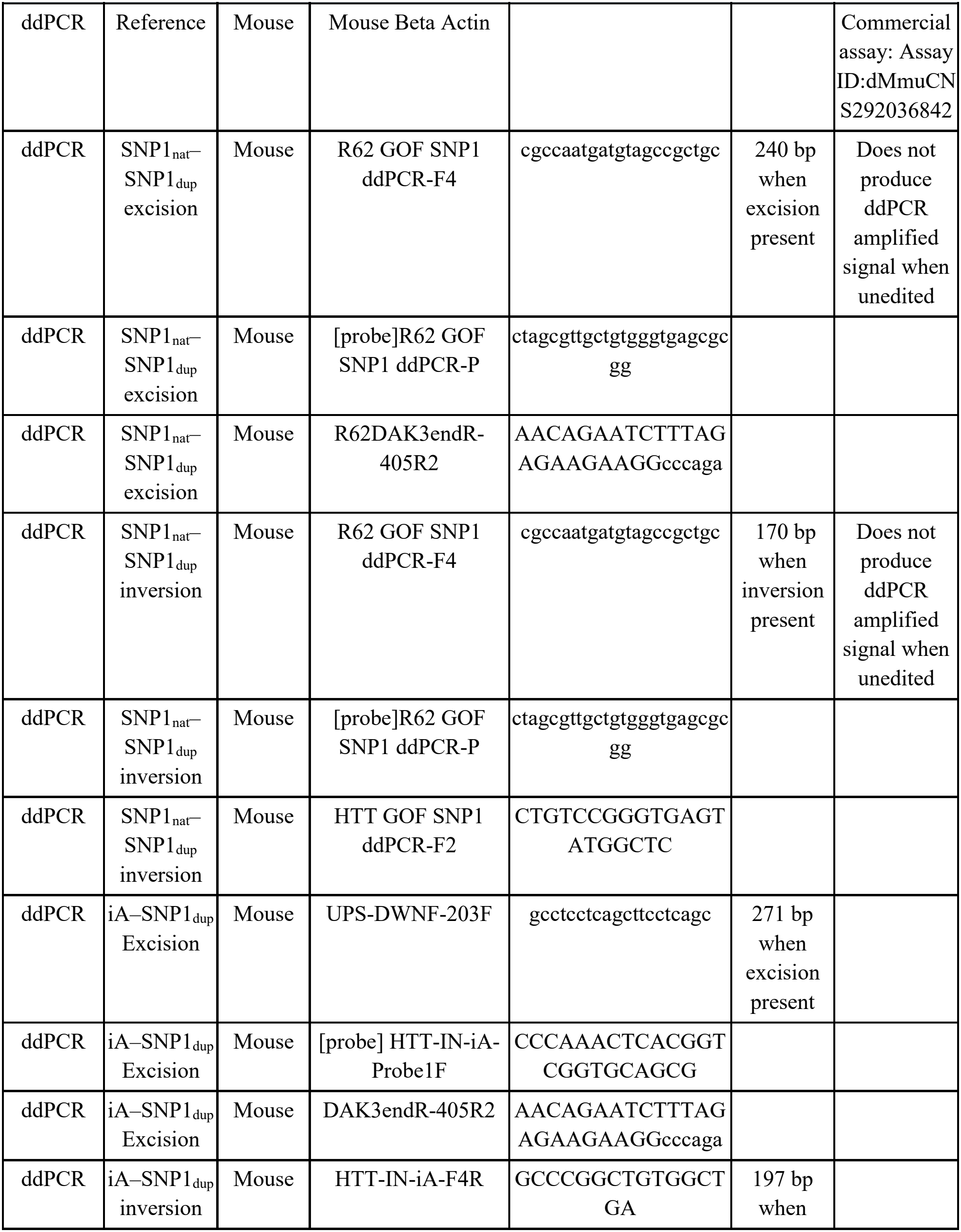
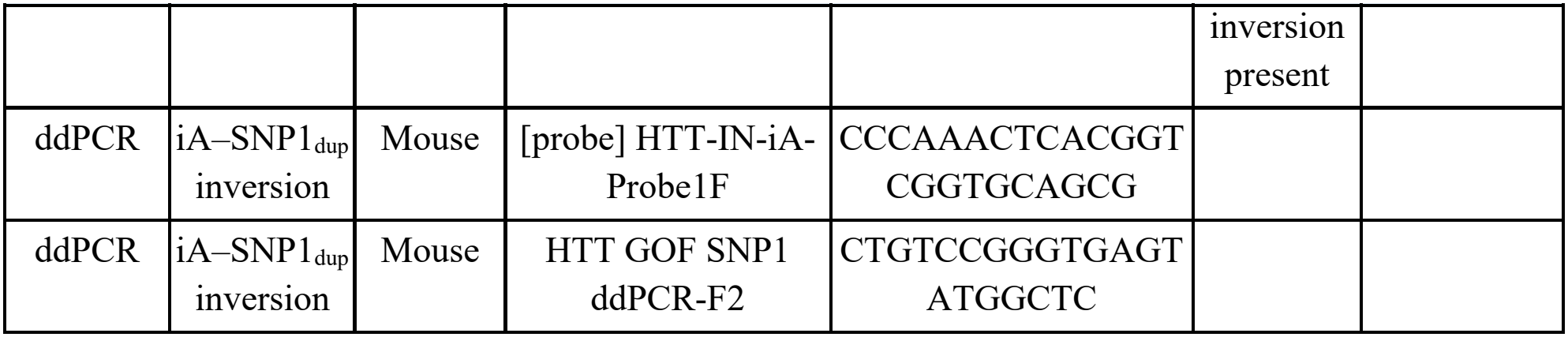
Primer sequences.

**Table S6:**
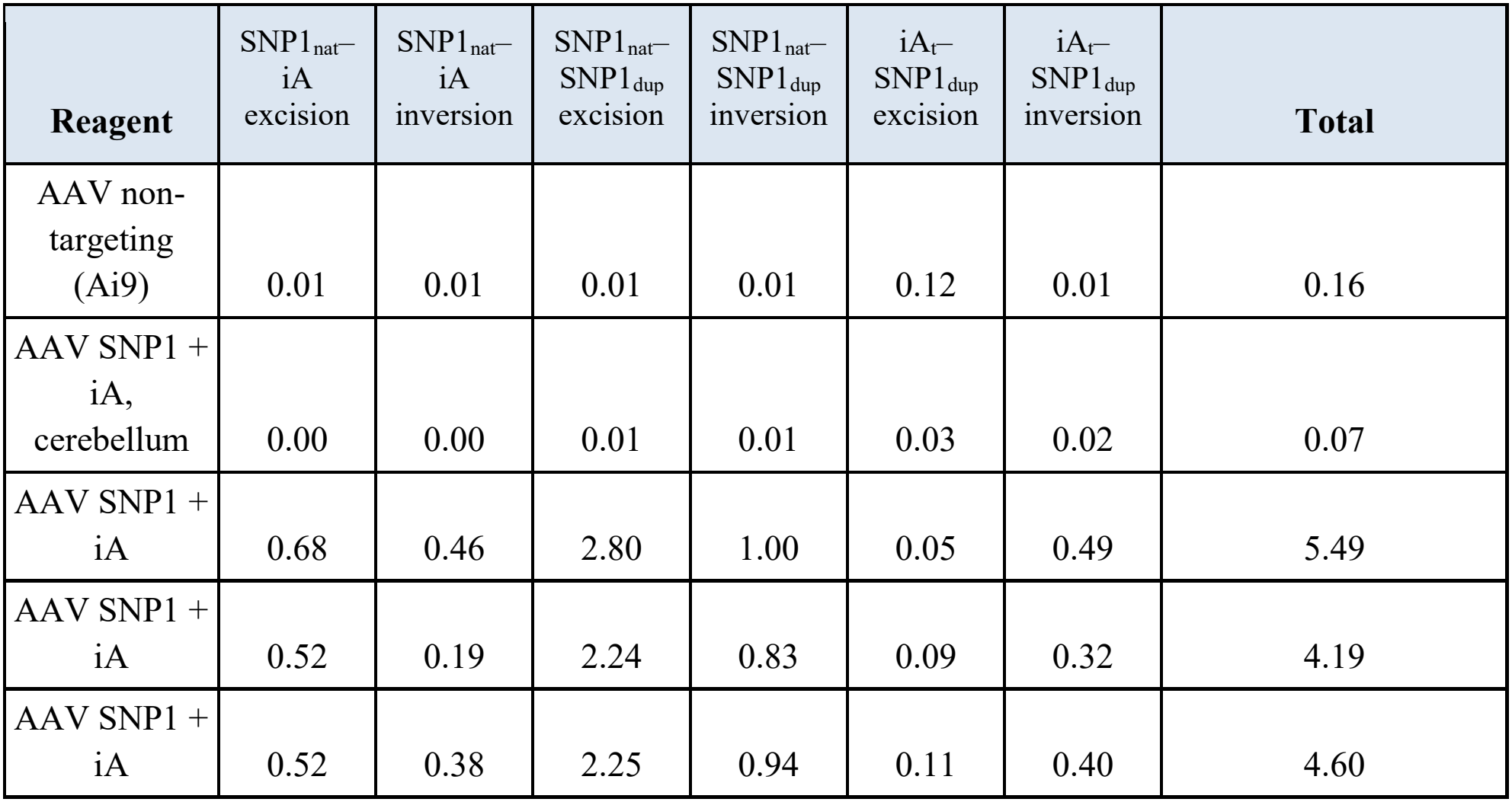

## ACKNOWLEDGEMENTS

This work was supported by the National Institutes of Health (grant U19NS132303) and the Innovative Genomics Institute. We thank the UC Berkeley Cell Culture Facility for their support. We are grateful to Scott Geller and the UC Berkeley DNA Sequencing Facility for Sanger sequencing support.

